# A generation-resolved model of four centuries of African American population history

**DOI:** 10.64898/2026.12.10.773088

**Authors:** Aydin Loid C. Karatas, Jazlyn Mooney

## Abstract

A population’s history unfolds generation by generation, yet commonly used demographic models compress complex histories into a small number of discrete events. Here, we introduce a generation-resolved model of African American population history spanning 15 generations from 1625 to 2000. Building on previous work, we combine historical records of forced migration, U.S. Census data, and genealogical estimates of ancestral origins to resolve effective population sizes and contributions from African, European, and previously admixed individuals across generations. Importantly, although the demographic history was constructed from historical records, rather than fitted directly to empirical genomic data, whole-genome simulations across the 22 autosomes recapitulated broad patterns of ancestry means and variation, genetic diversity, rare variation, linkage disequilibrium, and background kinship observed in 1000 Genomes Project comparison cohorts. These findings demonstrate that historical information can constrain demographic models that recover empirical genomic patterns, providing a customizable foundation for benchmarking genomic methods, investigating demographic assumptions, and conducting evolutionary simulations in recently admixed populations.

## Introduction

How ancestral populations change size, migrate, merge, split, and reproduce gives rise to genetic variation in modern populations. Conversely, observed variation allow us to infer the history of a species.^1^ Modelling this demographic history is a central objective of population genetics and links historical processes with diversity patterns in contemporary genomes.^2–9^ However, a demographic model’s ability to generate realistic patterns of genetic variation depends on whether model assumptions capture relevant features of a population’s history.^10^ For many human populations, commonly used demographic models are coarse representations that reduce complex histories into a small number of demographic events.^3,4,11–13^ While breakthroughs in sequencing technology, large-scale dataset generation, and methods development continue to improve our ability to recover the evolutionary history of the human species—including fine-scale, population-level demographic histories—advances in medical and population genetics require an accurate understanding a population’s genetic diversity, structure, and demographic history.^1,5,6,14–24^

The mismatch between genomic data and simplified models is particularly true for populations within the United States (U.S.), where population-level, genome-wide data is now becoming more accessible.^14–24^ Many populations represented in these resources contain recent ancestry from two or more source populations, such as African Americans, Puerto Ricans, Mexican-Americans. Referred to as admixed populations, these cohorts comprise substantial fractions of the U.S. population, yet remain underrepresented in genomic research.^11,14–27^ To address underrepresentation, recent studies have begun to infer broad diversity and demographic patterns across the U.S. within specific cohorts.^28–34^ This is important for admixed populations because insufficiently realistic demographic assumptions affect inferences and expectations about allele frequencies, relatedness, ancestry, rare variants, and disease-associated variation, directly impacting the interpretation and portability of genetic findings in medical research.^3,19,27,35,36^ Improving representation in genomics involves not only sequencing more populations but also developing demographic models that reflect their relevant histories.

The demographic history we model here is for one of the largest admixed populations in the U.S., African Americans.^26^ We model over approximately the last 400 years of U.S. history.^30,37^ Beginning with the forced migration of African individuals to the British American colonies through the transatlantic slave trade. We explicitly include the continued forced trafficking of African people during the colonial period and early history of the United States, the formation and continuation of admixed individuals across generations, and rapid population growth.^28,30,31,34,37^ We are able to do this because previous studies provided important components of the history and the genetic variation used in this model. Mooney *et al.* quantified the expected number of African and European ancestors that contribute to the ancestry of contemporary genomes.^28^ Hacker reconstructed the growth of the enslaved population from the early-1600s through the mid-1800s.^37^ Micheletti *et al.* reported ancestry patterns across different

African American cohorts as a result of transatlantic slave trade.^30^ Dai *et al.* used genetic and spatial data to identify migration routes and relatedness structures in several U.S. subpopulations, including African Americans.^33^ Baharian *et al.* modelled regional differences in ancestry and relatedness between African Americans within the U.S. due to Great Migration in the 1900s.^31^ Jin *et al.* demonstrated that the ancestral composition of simulated admixed individuals better fit empirical data under models with continuous gene flow from founder populations.^34^ Together, these studies describe complementary genealogical and historical processes, as well as the genetic similarity of African American populations. However, a generation-resolved model that combines ancestry proportions, population growth, reproduction among admixed individuals, and recapitulates genome-scale data in publicly-available datasets has remained lacking. As such, the evolutionary model we propose incorporates realistic ancestry fractions, historical data encapsulating the rates of slave importation, recent growth rates from the U.S. census, and recapitulates genomic summary statistics of a contemporary, African American-like population that possesses a large fraction of African ancestry.

We compare simulations from our model to empirical data from individuals of African Ancestry in Southwest, U.S. (ASW) in the 1000 Genomes Project (1kG).^14,17^ Though the ASW cohort is used as a U.S.-sampled population with predominantly African ancestry, we do not treat ASW as synonymous with the modeled population or as a complete representative of all people or populations that identify as African American. Rather, we use ASW as an empirical comparison to evaluate the broad patterns of genetic diversity from the model generated are compatible with those observed in an empirical population with recent African and European admixture.

We quantify genome-wide and chromosome level summary statics, including global ancestry, heterozygosity, nucleotide diversity, the site-frequency spectrum (SFS), linkage disequilibrium (LD), and genetic relatedness. In comparing these statistics between model simulations and the 1kG comparison dataset, we find our proposed model captures empirical trends. Taken together, our results provide a foundation for creating realistic, generation-resolved simulations that are informed by history and biology. Further, we show that four centuries of African American population history leave a recoverable signature on genetic diversity at the both genome-wide and chromosome level scale.

## Results

### Modeling African American Population History

We modeled fifteen generations of African American population history, from 1625 to 2000, by adding an admixed population (ADX) to an existing two-population, out-of-Africa model (Figure 1A).^8,9^ Genealogical studies on contributions from African (AFR), European (EUR), and previously admixed ancestors informed generation-resolved mixing proportions, while historical estimates of forced migration and natural population growth informed the ADX effective-size trajectory (Figure 1A–C; Supplementary Tables 1–2).^25,26,28,37,38^ Direct AFR ancestry remained the largest contribution through generation 6. By generation 7, parents from the preceding ADX generation contributed the largest proportion of ancestry. (Figure 1C; Supplementary Table 2). In a similar view, the effective population size (*N_e_*) contribution from with U.S.-born individuals first exceeded the imported contribution in generation 6 (Figure 1B–C; Supplementary Table 1).

**Figure 1:**
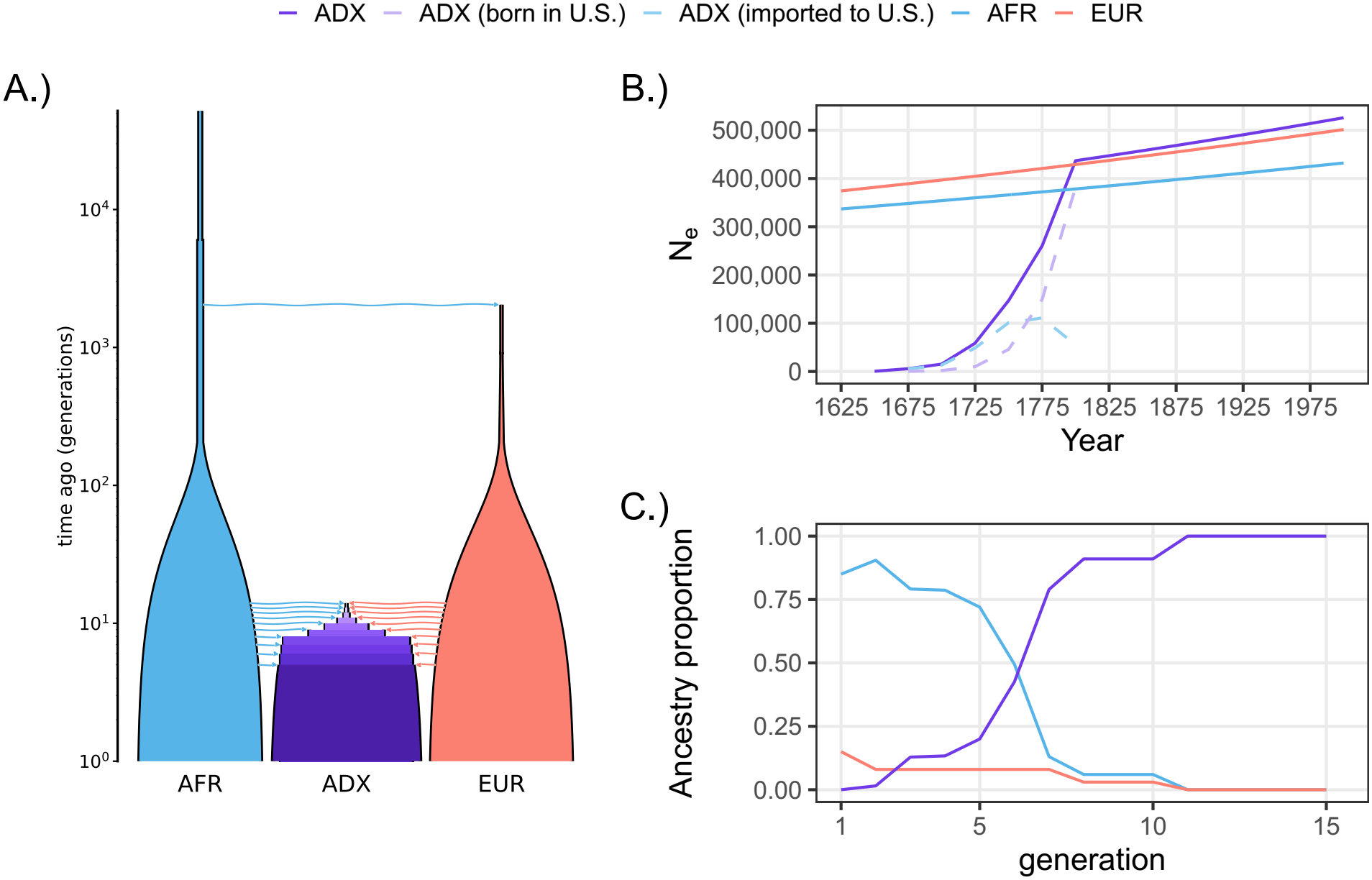
Generation-resolved model of African American population history. A.) Demographic model combining the African (AFR) and European (EUR) populations from Tennessen et al. and Fu et al. with fifteen generations of admixed population history (ADX), spanning 1625–2000. B.) Effective population size (Nₑ) trajectories under the Tennessen-consistent model. Dashed curves distinguish the historical contributions from individuals born in the United States and individuals forcibly imported to the United States. C.) Generation-specific mixing proportions from AFR, EUR, and the preceding ADX generation. These proportions describe contributions to each new generation, rather than the cumulative ancestry proportions of contemporary individuals.

We tested two growth trajectories that share the same early history and mixing proportions but differ in how early they transition from historical size calculations to modern exponential growth. The Tennessen-consistent model (T.C.) reached a final ADX effective size of approximately 526,000, which recapitulates the canonical Tennessen populations, but did not fully exhaust all historical data. The large-growth model (L.G.) fully exhausted historical growth and reached approximately 3.73 million. We compared how strongly this difference in later growth affected present-day genetic variation (Figure 1B; Supplementary Figure 1; Supplementary Table 1).

We evaluated the simulated populations against whole-genome data from the 1000 Genomes Project (1kG).^14,17^ The empirical comparison comprised individuals with African ancestry in the Southwest United States (ASW), Yoruba individuals in Ibadan, Nigeria (YRI), and Utah residents with Northern and Western European ancestry (CEU). We did not aim to reproduce these three cohorts or treat ASW as representative of African American communities. Rather, they provide an empirical analogue for asking whether the model generates plausible patterns of ancestry, genetic variation, and relatedness in human populations with differing histories of admixture.

Each growth model was analyzed after matching simulated SNP density to the empirical data, yielding T.C.D. and L.G.D. The base simulations contained substantially more SNPs than the masked 1kG comparison.^14,17^ For example, on chromosome 1, T.C. produced approximately 5.03 million variant sites among AFR, ADX, and EUR, while the masked 1kG data contained 1.67 million among YRI, ASW, and CEU. Density matching brought the simulated count on that chromosome to approximately 1.67 million and allowed us to assess how variant selection affected genotype-based comparisons (Supplementary Table 11). Additionally, SNP counts from T.C. and L.G. simulations generated directly with the retained 1kG population sample sizes showed greater SNP densities than the 1kG cohort, further incentivizing the need to assess simulated data under empirical constraints.

### African Ancestry Proportions

Across the simulated growth models, ADX reproduced broad patterns in both the mean and standard deviation of African ancestry observed in the empirical ASW comparison (Figure 2A–B; Supplementary Figures 2–3). Mean African ancestry ranged from 77.96% to 79.09% across chromosomes in T.C. ADX and from 79.29% to 83.02% in T.C.D. ADX. Corresponding ASW estimates ranged from 77.91% to 85.30%, with a genome-wide mean of 83.01% (Figure 2A; Supplementary Figure 2A; Supplementary Table 3). Although the base simulations generally had lower point estimates, no significant difference was detected between the chromosome-level ADX means and the genome-level ASW mean (Supplementary Figure 3A). T.C. and L.G. also produced similar mean ancestry despite their different final effective sizes (Supplementary Figure 3B). The transition from base simulations to SNP-density-matched, simulated data significantly increased estimated African ancestry (Supplementary Figure 3B). The base summaries used tree-sequence-derived ancestry, whereas the density-matched summaries used genotype-based, inferred ancestry, the shift reflects the combined effects of variant selection and ancestry estimation.

**Figure 2:**
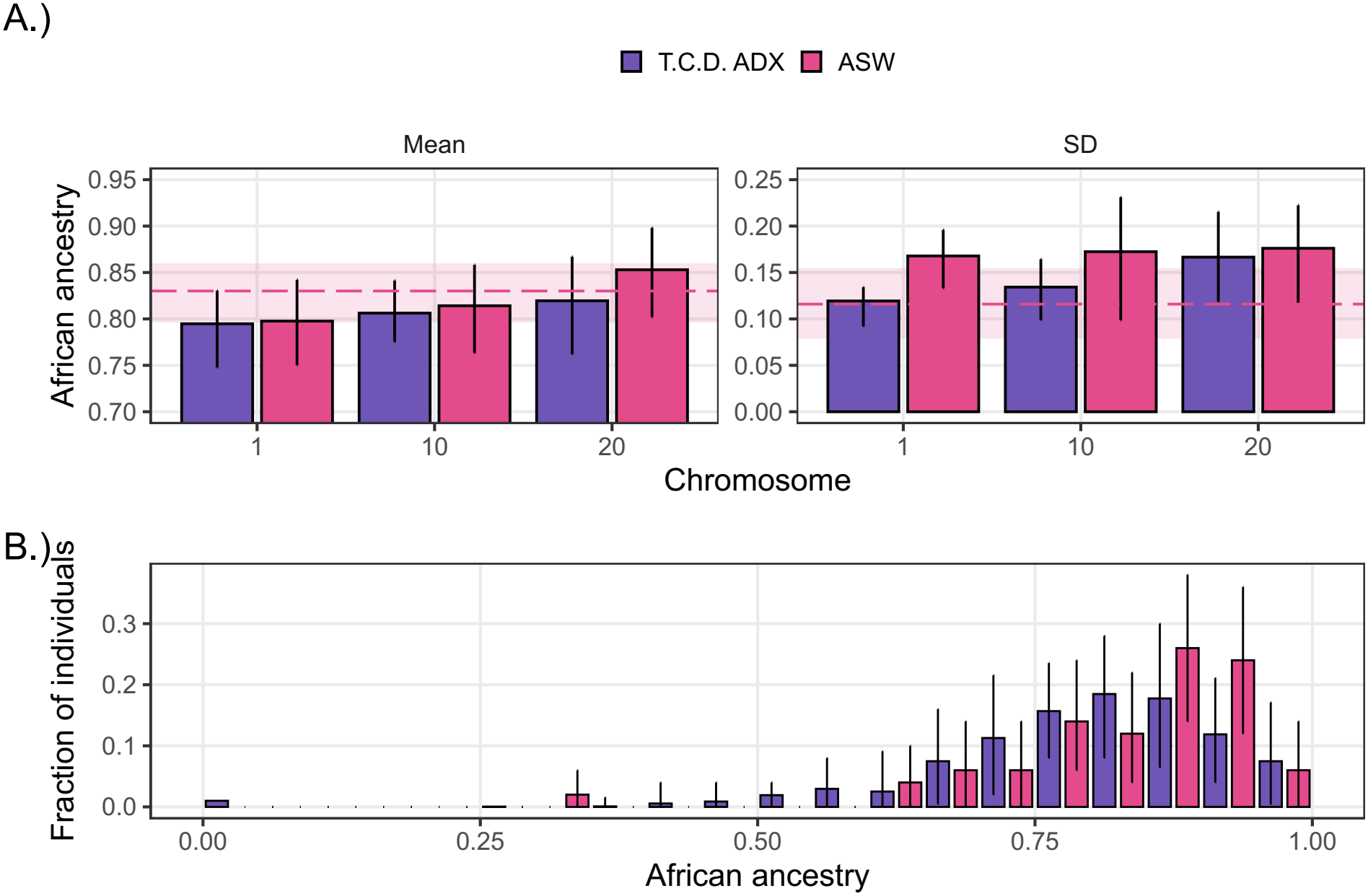
Mean and standard deviation of African ancestry in simulated and empirical admixed samples. A.) Mean and standard deviation (SD) of individual African ancestry proportions on chromosomes 1, 10, and 20 in SNP-density-matched Tennessen-consistent simulations (T.C.D. ADX) and the 1000 Genomes ASW cohort. Dashed horizontal lines show the corresponding genome-wide ASW estimates, with shaded bands indicating bootstrap 95% confidence intervals. B.) Distributions of individual ancestry proportions for simulated chromosome 1 and genome-wide ASW, shown as fractions of individuals in ancestry bins of width 0.05. Ancestry was inferred from genotype data using ADMIXTURE at K = 2. Simulated bars show means across 50 replicates, with error bars spanning the 2.5th–97.5th percentiles; empirical error bars show bootstrap 95% confidence intervals.

The simulations also generated a substantial spread of ancestry proportions among individuals. Chromosome-level ancestry standard deviations ranged from approximately 11.0% to 18.0% in T.C. ADX and from 11.4% to 19.1% in T.C.D. ADX, compared with 13.7% to 23.9% in ASW (Figure 2A; Supplementary Figure 2A; Supplementary Table 4). Simulated point estimates were generally lower than the corresponding ASW estimates, but none of the adjusted chromosome-level ADX–ASW standard-deviation differences were significant (Supplementary Figure 3A). Thus, the model captures ancestry dispersion on a scale compatible with the empirical comparison. We note that ancestry standard deviation generally increased as chromosome size decreased, a secondary pattern within the broader agreement in ancestry summaries.

The simulated and empirical ancestry distributions largely overlapped (Figure 2). However, we do not interpret this agreement as evidence that we simulated ASW or reconstructed a single African American community. The historical and census inputs aggregate across communities with distinct demographic histories, and the resulting model represents a broad demographic trajectory. Differences in distributional shape are therefore expected even when the mean and dispersion are compatible with an empirical analogue. For example, although ASW extended further toward high African ancestry than our simulated mean (Figure 2B; Supplementary Figure 2B). Nevertheless, generation-specific mixing generated substantial ancestry variation among individuals often seen in empirical studies of African ancestry in the U.S. (Figure 2A; Supplementary Figure 2A).^14,17,28,30,31,39^

### Summaries of allele frequency

Summaries of allele frequencies revealed how population size, admixture, and shared ancestry have shaped variation across genomes, and the model recovered several complementary features of genetic variation. First, we quantified nucleotide diversity (*π*), the average number of genotyping differences between two randomly selected individuals from a population. ADX and AFR had similar *π* in the base T.C. simulations, and both exceeded EUR (Figure 3A; Supplementary Table 5). Bootstrap intervals of AFR–ADX differences were detected on many chromosomes, but these differences were close to zero in magnitude—typically around 10^−6^ or less—compared with AFR–EUR differences around 10^−4^. AFR–EUR and ADX–EUR differences were consistently positive and roughly two orders of magnitude larger than AFR–ADX differences (Supplementary Figure 6A). Empirical YRI and ASW *π* values were likewise close, while both exceeded CEU, recovering a population ordering analogous to that in T.C. and T.C.D. (Supplementary Figure 6B).

**Figure 3:**
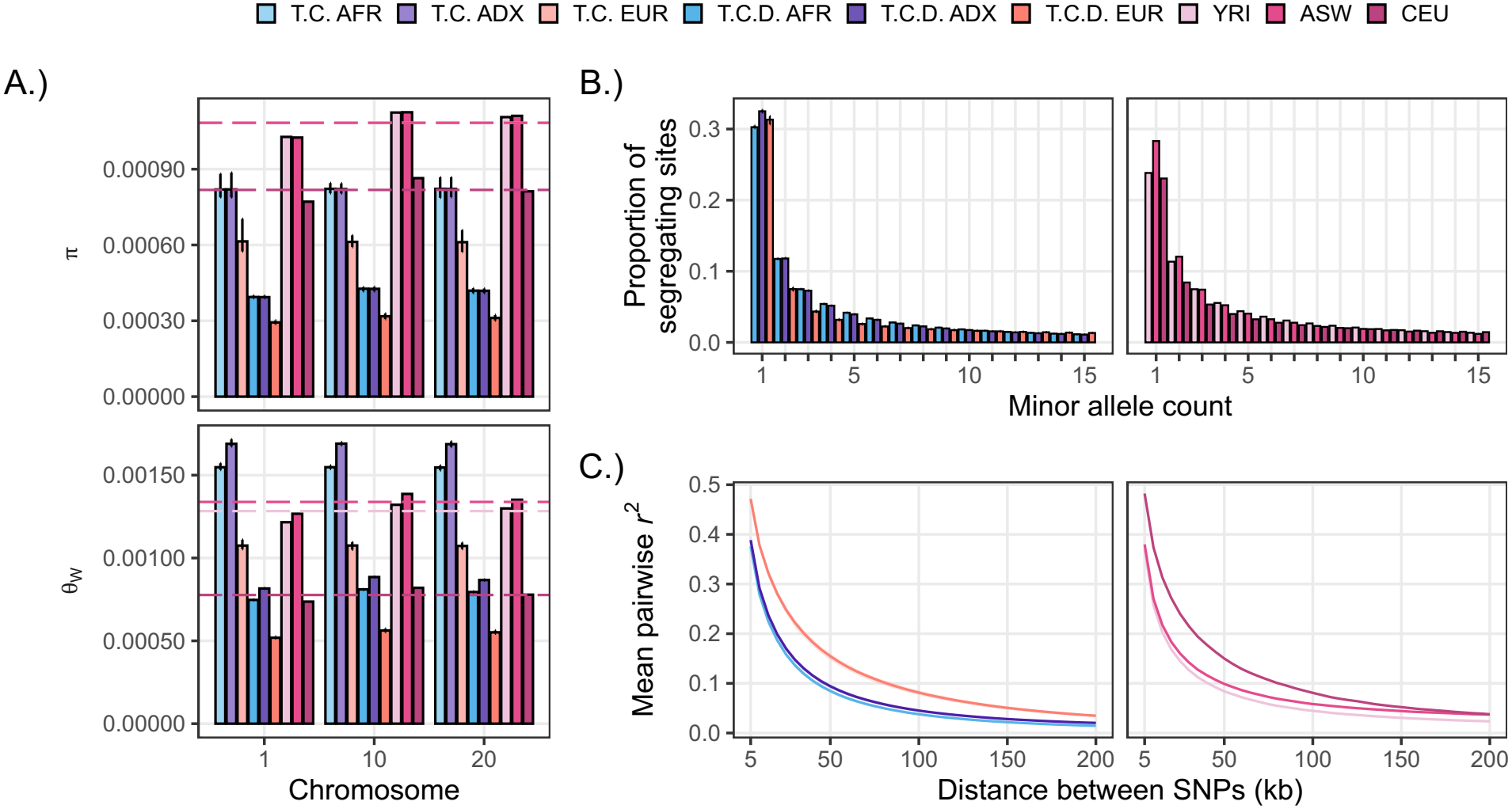
Genetic diversity, allele-frequency spectra, and linkage disequilibrium in simulated and empirical populations. A.) Nucleotide diversity (π; upper panel) and Watterson’s θ (θ_W_; lower panel) on chromosomes 1, 10, and 20 in base Tennessen-consistent simulations (T.C.), their SNP-density-matched counterparts (T.C.D.), and empirical YRI, ASW, and CEU samples. Density-matched and empirical estimates use callable intergenic regions. Dashed horizontal lines indicate population-specific genome-wide empirical estimates. B.) Chromosome 1 site-frequency spectra for T.C.D. and empirical populations, projected to 100 haplotypes and expressed as proportions of segregating sites. Minor-allele-count bins 1–15 are displayed. C.) Chromosome 1 linkage disequilibrium decay measured as mean within-population r² in 5-kb distance bins from 5 to 200 kb. Simulated estimates summarize 50 replicates; error bars and shaded bands span the 2.5th–97.5th percentiles. Empirical diversity, spectrum, and LD values are observed estimates without bootstrap intervals.

Watterson’s *θ* (*θ*_W_) revealed a complementary pattern, since, by construction, it gives a greater weight to rare variation than *π*. In T.C., ADX exceeded AFR, which exceeded EUR; in 1kG, ASW likewise exceeded YRI, which exceeded CEU. T.C. ADX *θ*_W_ ranged from 0.001181 to 0.001690 across chromosomes. Genome-wide empirical *θ*_W_ was 0.00133846 in ASW, 0.00128319 in YRI, and 0.00077686 in CEU (Figure 3A; Supplementary Figures 4A and 6A–B; Supplementary Table 6). Together, *π* and *θ*_W_ captured an informative feature of the admixed population: ADX remained close to AFR in average pairwise diversity while carrying more segregating variation.

The site-frequency spectrum (SFS) further showed that the model reproduced an enrichment of the rarest variants in the admixed population. On chromosome 1, T.C. ADX had approximately 468,191 projected singletons, followed by AFR with 424,363 and EUR with 248,633. Singletons constituted the largest fraction of the ADX spectrum (0.324), compared with EUR (0.311) and AFR (0.302). In 1kG, ASW likewise had the highest singleton count and proportion, although YRI’s singleton proportion slightly exceeded CEU’s. The simulations therefore reproduced the empirical enrichment of singletons in the admixed cohort while retaining differences in source-population ordering, possibly due to the higher growth rate attribute to EUR by the existing model (Figure 3B; Supplementary Figures 4B, 5A–B, and 7A–B; Supplementary Tables 7–8).

Finally, we examined linkage disequilibrium (LD), measured as pairwise *r^2^*, between variants. We once again observed a broad agreement of patterns between simulations and empirical data. In T.C., EUR LD exceeded ADX, which exceeded AFR across the evaluated distance bins. The empirical cohorts showed the analogous ordering at short distances, although ASW and CEU were close at 200 kb. SNP-density matching lowered simulated LD in the longer distance bins examined, demonstrating that variant selection materially affects comparisons of LD levels and curve shapes (Figure 3C; Supplementary Figures 4C and 8A–B; Supplementary Table 9).

Across these measures, simulated ADX exhibited AFR-like diversity, an excess of segregating and singleton variation, and LD intermediate between AFR and EUR. The empirical ASW comparisons recovered several of the same population relationships. At the same time, differences in absolute values, source-population ordering, and sensitivity to SNP-density matching make clear that suitability should be assessed for the particular statistic and application of interest (Figure 3A–C; Supplementary Figures 4–9).

### Kinship structure

Population growth and admixture shape how recently individuals share ancestors and, consequently, the distribution of genetic similarity within a population. We assessed this distribution with KING kinship coefficients, genotype-based estimates of pairwise relatedness. In the base T.C. simulations, within-population coefficients among unrelated individuals cluster more tightly near zero in simulated AFR than in ADX or EUR: the proportion of pairs in the ([-0.01, 0)) bin were 0.151, 0.133, and 0.126, respectively. The contrast is preserved in terms of order and more pronounced after density matching, with corresponding T.C.D. proportions of 0.366, 0.254, and 0.243 (Figure 4; Supplementary Figures 10–11A; Supplementary Table 10).

**Figure 4:**
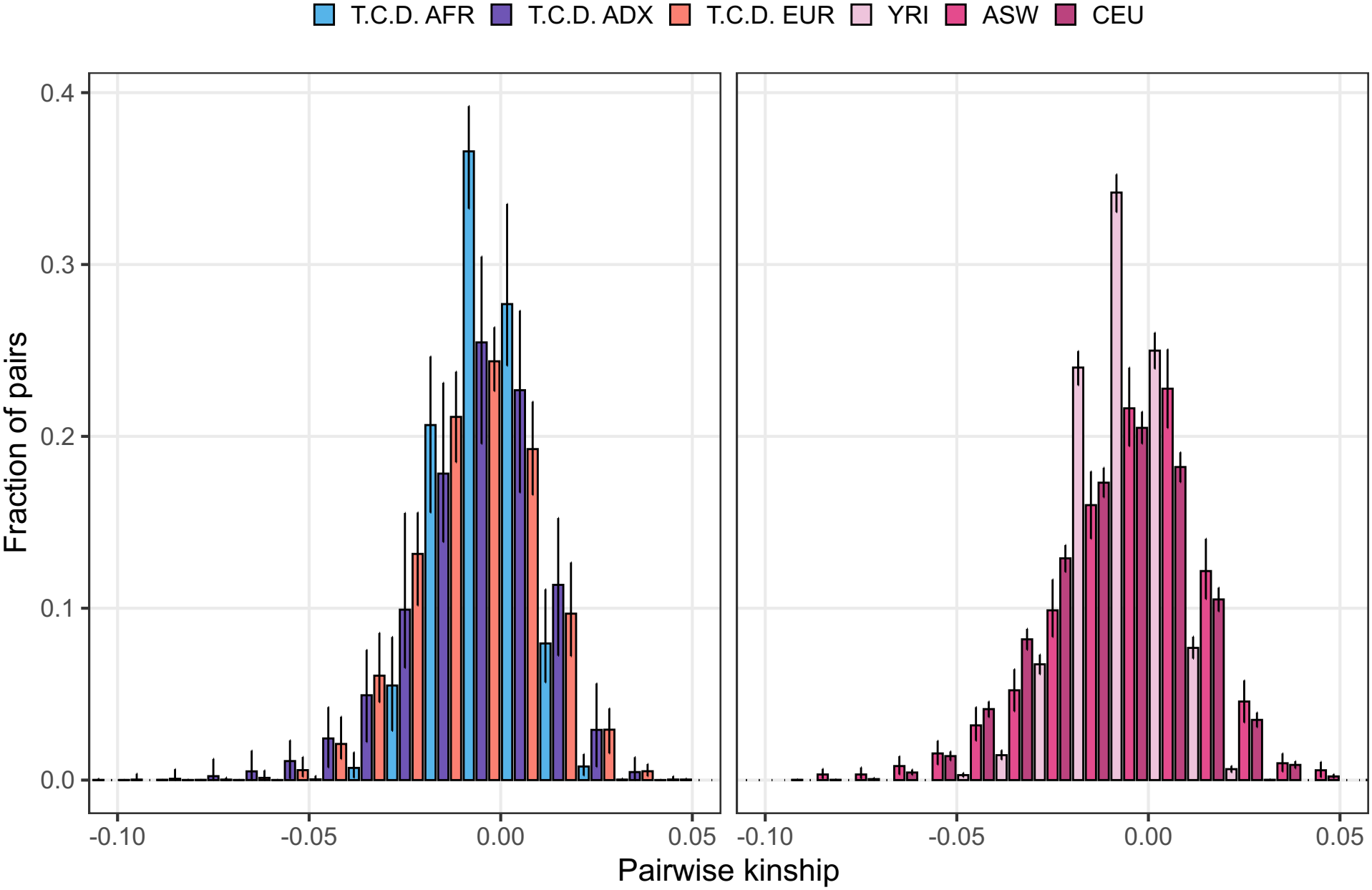
Distributions of within-population KING kinship coefficients among unrelated individuals. Chromosome 1 KING coefficients in SNP-density-matched Tennessen-consistent simulations (T.C.D.; left) and empirical 1000 Genomes populations (right). Bars show the fraction of within-population pairs in coefficient bins of width 0.01, with populations distinguished by color. Analyses include individuals retained as unrelated using a KING cutoff of 0.0442. Simulated bars show mean bin proportions across 50 replicates, with error bars spanning the 2.5th–97.5th percentiles. Empirical error bars show bootstrap 95% confidence intervals obtained by resampling pairwise coefficients.

The narrowing of the simulated kinship distribution after density-matching should be considered when comparing differences between the base simulations and the empirical cohort (Supplementary Figure 10; Supplementary Table 10).

The empirical data showed a similar broad pattern. YRI had a strong peak in the [−0.01, 0) bin, with approximately 34% of pairs falling within this range, consistent with little or no estimated relatedness. Whereas ASW had its highest bin at [0, 0.01), with approximately 23% of pairs and indicated similarly low kinship with a slight positive shift compared to YRI. Accordingly, the density-matched simulations and empirical cohorts shared a broad concentration near zero, although the frequencies of pairs within individual bins differed. For example, we observed sharper peaks for the simulated AFR and empirical YRI, relative to either the simulated (ADX) or empirical (ASW) admixed cohorts (Figure 4; Supplementary Figures 10–11; Supplementary Table 10).

Importantly, this pattern emerged without imposing explicit pedigree structure or fitting the simulations to empirical kinship distributions. Instead, the pattern arose from the modeled effective population sizes, population growth, and generation-specific admixture contributions. These results indicate that the model captures the broad relationship between admixture and within-population genetic similarity through the imposed demographic parameters, although it does not reproduce every feature of the empirical distributions.

## Discussion

Demographic models connect genomic observations to historical processes and provide foundations for study design and methods development by allowing researchers to compare theoretical assumptions to empirical observations.^5,6^ Here, we introduce a generation-resolved model of African American population history that integrates previous work,^8,9^ which explicitly represents the forced migration, contributions from African and European source populations, and previously admixed individuals across generations as well as natural population growth. We used U.S. Census data, transatlantic slave trade records, and genealogical estimates of ancestral origins to resolve both effective population size and admixture rates through time.^28,37^ The model converts these documented events into explicit demographic parameters rather than reducing history to a few admixture events.

The model’s principal advancement is not only its generation-resolved representation of African American population history, but also that it provides a strategy for integrating complex, historically-informed demographic parameters into evolutionary simulations. Our results supports previous work on African American admixture models, which demonstrated that models informed by historical granularity fit empirical data better that models with a limited number of admixture pulses.^34,40^ Our approach allows researchers to vary the timing and magnitude of admixture as well as the rate of population growth, moving beyond a fixed number of admixture pulses while retaining the flexibility required for method development and genome wide analysis. Despite being constructed partly by non-genetic historical information, the model largely recapitulates empirical data. Principally, we found general compatibility in ancestry means and variation, diversity, rare variation frequency, linkage disequilibrium decay, and background kinship between our simulation and empirical data from individuals with African ancestry in the Southwest United States (ASW), Yoruba individuals in Ibadan, Nigeria (YRI), and Utah residents with Northern and Western European ancestry (CEU) from the 1000 Genomes Project (1kG, Fig. 1–4).^14,17^ By integrating publicly available historical and census records with genetic knowledge and empirical genomic evaluation, our approach provides researchers with an explicit, customizable demographic foundation for designing simulations tailored to their study questions.

Recent demographic history informed by historical and census records reproduced broad empirical patterns across several genomic summary statistics. Although the African and European source populations were inherited from the Tennessen–Fu model,^8,9^ and the admixture proportions incorporated previous genetic ancestry estimates, the recent ADX effective-size trajectory was constructed from historical information without fitting it directly to an empirical site-frequency spectrum. Nevertheless, the resulting admixed population recovered several observed relationships in diversity, rare variation, LD, and background kinship. Ferrari *et al.* showed that demographic models can agree most strongly with statistics informative during their original inference, motivating evaluation beyond those measures.^10^ The agreement across multiple genomic summaries that were not used to construct the recent effective-size trajectory supports the plausibility of the model and highlights the complementary value of historical records. Finally, our results highlight that when suitable census and genealogical information is available, it can constrain demographic models that generate reasonable genomic patterns without requiring each feature to be directly fitted.

At the same time, differences between simulated and empirical data illustrate limitations. For example, the simulations contained an excess of variants, even after matching empirical sample sizes. This may partly reflect simulations being an idealized representation of genomic variation, without the sequencing, genome assembly, and filtering limitations that can reduce variant detection in empirical datasets (Supplementary Table 11). Additionally, the New York Genome Center phased VCFs excluded project-wide singleton variants before phasing.^14^ We suspect this filtering choice contributed to the excess of simulated segregating singletons and Watterson’s *θ*, with a smaller expected effect on nucleotide diversity (*π*) since singletons contribute little to pairwise differences across all pairs. Thus, empirical *π* can remain higher than simulated values despite singleton filtering, because differences in variation at higher allele frequencies may outweigh the loss of singleton contributions. Ascertainment bias in the ASW data could also contribute to differences in variant counts and downstream genomic summaries by influencing which variants are detected and retained,^41^ although its contribution to the observed discrepancies remains unresolved. These differences reinforce that it is imperative that users of demographic models understand their limitations, especially since commonly used human models reduce complex histories into a small number of pertinent events. ^3,4,10–13^

Ancestry proportions can vary substantially among individuals, making ancestry heterogeneity an important consideration when evaluating demographic models of recently admixed populations. For example, Cheng *et al.* estimated the standard deviation (SD) of European ancestry in African Americans to be 8–15%;^42^ Mooney *et al.* derived the SD range for African ancestry to be 8–15% as well;^28^ several other studies of admixed populations in the U.S. converged onto similar findings.^30,31,39^ Our simulations generated substantial chromosome-level ancestry variation compatible with ASW, supporting this model’s potential use in evaluating methods affected by ancestry heterogeneity (Fig. 2; Supplementary Figs. 2–3). We also observed a tendency toward larger SD in ancestry on shorter chromosomes. We believe this is due to averaging across ancestry across genomic segments, and longer chromosomes providing more opportunities for recombination while shorter chromosomes are more likely to reflect only a few stochastic recombination events within genealogies. Consequently, chromosome length provides one biological explanation for this pattern, with its magnitude depending on the admixture history and recombination landscape.^43,44^

The two growth parameterizations provide alternative assumptions about the recent effective size of the modeled population. T.C. offers continuity with the Tennessen–Fu demographic framework and reaches a contemporary ADX effective size of approximately 526,000, whereas L.G. incorporates the historical record over a longer interval and reaches approximately 3.73 million (Fig. 1; Supplementary Fig. 1; Supplementary Table 1). Effective sizes in the millions are consistent with estimates obtained for some recently expanding human populations. For example, Schraiber *et al.* inferred an effective size of approximately 31 million over the most recent seven generations from non-Finnish European samples in gnomAD;^45^ Gao and Keinan also estimated recent European effective sizes on the order of millions.^46^ These findings provide context for considering the L.G. trajectory for the simulated African American population. Despite an approximately sevenfold difference in terminal effective size, T.C. and L.G. generated broadly similar ancestry summaries, nucleotide diversity, site-frequency spectra, LD decay, and background kinship distributions (Supplementary Figs. 3–4 and 9–11). Adjusted comparisons detected small increases in Watterson’s *θ* under L.G. on chromosomes 6 and 8, indicating some sensitivity to the alternative growth trajectory. These results suggest that many of the evaluated genomic patterns are relatively robust to this difference in recent growth, while providing limited resolution for distinguishing the two recent terminal effective sizes.

Interpreting these comparisons also requires distinguishing the scope of the demographic model from the identities and histories of the people represented in empirical datasets. Our historical and census inputs aggregate across communities with distinct experiences of migration, growth, and reproduction, whereas ASW provides one sampled comparison cohort.

Compatibility with ASW supports the plausibility of several modeled genomic features, while differences in ancestry-distribution shape may reflect community-specific histories absent from the aggregate model. These limits connect to the concerns that broad ancestry categories can obscure continuous variation and historical depth, particularly when they are treated as biological definitions of social groups.^27,47,48^ Moreover, ancestry proportions do not uniquely identify the sequence of demographic events producing them or directly count genealogical ancestors, whose genetic contributions depend on timing and inheritance.^28,30,31^ Our AFR, EUR, and ADX categories consequently represent approximations for specified demographic questions. Generation-level resolution makes aspects of that history explicit while retaining limitations associated with broad source categories.

Our model provides a resource for studying African American population history and a general approach for integrating historical information, demographic assumptions, genomic simulation, and empirical evaluation. Immediate applications could include benchmarking global and local ancestry inference, investigating demographic assumptions in rare-variant analyses, and evaluating relatedness estimators in admixed samples. Our approach could be adapted to construct historically informed simulations for other admixed populations represented in biobanks. Because each demographic process is represented explicitly through time researchers can modify individual components (e.g. ancestry contributions, population growth, regional structure, assortative mating, pedigrees, and selection) and evaluate their respective genomic consequences. Future extensions could incorporate spatial structure, assortative mating, explicit pedigrees, and selection. The framework could be coupled with quantitative-genetic models to investigate how recent demography, ancestry heterogeneity, linkage disequilibrium, and relatedness influence complex-trait architectures, association studies, rare-variant analyses, and polygenic prediction. Importantly, by connecting documented history to contemporary genomic variation, our model enables researchers to evaluate genomic methods under population-specific demographic assumptions that better reflect the histories and genomic diversity of the people being studied.

## Methods

### Overview of Demographic Model

A broad overview of the model is provided here, with more detail in subsequent sections. The model of African-American population history used an existing out-of-Africa model proposed by Tennessen *et al*.^8^ Parameters on early human effective population size (*N_e_*), the out-of-Africa bottleneck, and growth and migration rates of the canonical African and European population were provided by Fu *et al.* and accessed via the “Two population out-of-Africa” model under the stdpopsim browser catalogue for *Homo sapiens*.^5,6,9^ We defined the first admixed generation to begin in 1625 C.E. and continue for fifteen 25-year generations to the year 2000 C.E.—the generation duration here is from the existing model.^8,9^ We allowed African, European, and admixed individuals to contribute ancestry to the next generation. The mixing proportions were from estimates by Mooney *et al*. on the expected African, European, and African American ancestry fraction per generation (Supplementary Table 2).^28^ Generation-wise *N_e_* took one 3 forms: (1) initialization based on the founding African and European contributors; (2) mixed contributions from distinct sources during the 1600s–1800s; (3) modern exponential growth consistent with Tennessen *et al*., Fu *et al.*, and the U.S. Census (Supplementary Table 1).^8,9,25,26^ In particular, *N_e_* during the 1600s–1800s resulted from both the population of imported individuals and the growth rate of the U.S.-born slave population; these historical parameters were provided by Hacker.^37^

### Estimating Historical Effective Population Sizes

We used the historical data provided by Hacker to initialize and grow the admixed population up until a phase of exponential growth.^37^ Historic data was provided in periods of 10 years from 1610–1860, then periods of 1 year from 1860–1865. Our proposed model outlines fifteen 25-year generations that begin in 1625. We transformed the historical data into generation-wise data with the following rules. First, birth counts and individuals imported were apportioned by the fraction of each historical period falling within a generation and then summed, assuming the count variables were uniformly distributed across historical periods. Second, birth rates are averaged with weights equal to product of person-years lived in a period and the period’s overlap with a generation in question. For clarity, the person-years lived column from Table 1 of Hacker represents the historical amount of population exposure represented by the period.^37^ Then, the transformed rates were normalized by the sum of all period weights that overlap the generation in question. Multiplying transformed rate by the period-generation overlap would estimate the exposure belonging to that portion of the period. Thus, a rate from a period with more person-years has more influence on the generation-level rate. Third, admixed population sizes at the beginning and end of generations are linearly interpolated, since a 25-year generation boundary can fall inside a 10-year historical period. For a historical period *p* that spans years *a_p_* to *b_p_*, with beginning and ends sizes of *N_p_*_,*a*_ and *N_p_*_,*b*_, respectively, we calculated the census size for a requested year *y* as

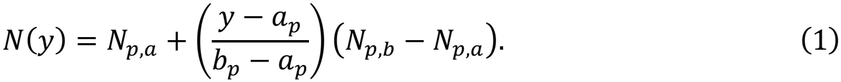

With these values now in generation space, we continued with our estimation of the effective number of individuals reproducing in the population, *N_b_*, as a proxy for *N_e_*.

We initialized the population founding pool generation, *G*_0_, established between 1610-1625 with the historical data from Hacker^37^. We interpolated *N*(1625) within the 1620–1630 historical period with equation 1. The potential African parents, *F*_AFR_, are then defined as *N*(1625) minus the number of births in *G*_0_, denoted as *B*_0_, plus the number of historical imports in *G*_1_, denoted as *I*_1_. The potential European parents, *F*_EUR_, are defined at 15% of *F*_AFR_, as approximated from Figure 5 and Table 3 from Mooney *et al*.^28^ Taking into account a historical approximation of a 2-to-1 male-to-female ratio among African founders, an entirely male European founder pool,^28,37,38^ and treating the African-European partitioning of founders as a panmictic metapopulation, we used equation 1 from Waples^49^ to define

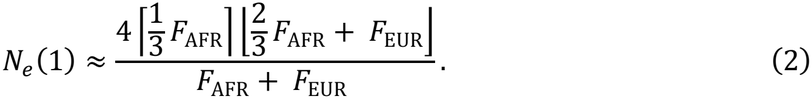

Second, we modeled the next 𝒢_1_ generations of the admixed population growth as a function of individuals born in the U.S. and individuals imported by assuming a panmictic metapopulation of those two partitions. We assumed equal sex ratios in the U.S. born partition, each individual had an equal chance to produce offspring, and the number of offspring per individual is well-approximated by a Poisson. For *g* ∈ {2, …, 𝒢_1_}, we used equation 3 from Waples^49^ to define

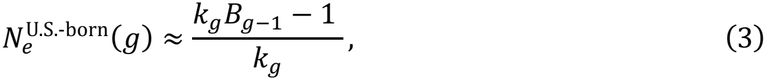

where *k*_g_ is the birth rate in generation *g* and *B*_g−1_ defined births in the previous generation— considered here as adults that would give rise to generation *g*. Following the same logic that defined equation (2), the imported partition has *N_e_* approximately equal to

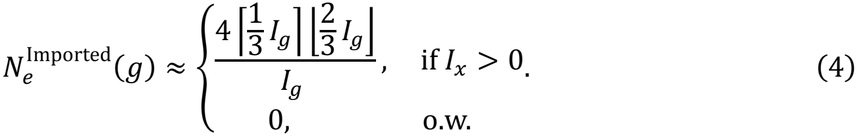

Therefore, for generation *g* of mixed growth, we have

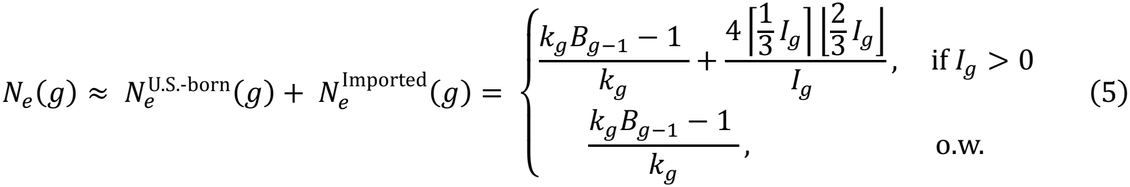

Third, consider that Tennessen *et al.* and Fu *et al.* defined a modern growth rate for the canonical African and European populations.^8,9^ In concordance with the existing model, we modeled the final G_2_ generations under an exponential growth trajectory, consistent with the implementation of Tennessen *et al.* by Fu *et al.* on stdpopsim.^5,6,8,9^ Growth is anchored at *N_e_*(G_1_ + 1) such that for *g* ∈ {G_1_ + 2, …, G_1_ + G_2_}, we have

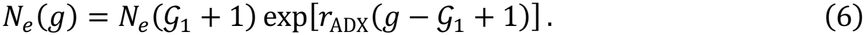

Here, *r_A_*_D*X*_ = 1.15*r*_EUR_, where *r*_EUR_ is the modern European growth rate from the existing model and 1.15 was calculated as a reasonable multiplier based on U.S. Census records.^8,9,25,26^

As a final note, the choice of G_1_ and G_2_ determines the final *N_e_* for the simulated African American cohort. We modeled the admixed cohort under two parameterizations: (1) G_1_ = 6 and G_2_ = 8 resulted in a model whose final admixed *N_e_* value is similar to Tennessen *et al.*—we refer to this parameterization as the Tennessen-consistent (T.C.) model; (2) G_1_ = 9 and G_2_ = 5 fully exhausted historical data from Hacker and resulted in a terminal *N_e_* an order of magnitude higher than the T.C. model—we refer to this parametrization as the large growth (L.G.) model (Supplementary Table 1).

### Estimating Historical Admixture Proportions

We denoted *s^AFR^_g_, s^EUR^_g_*, and ℎ_*g*_ as the *g*-th generation admixture proportions from African ancestry, European ancestry, and African American ancestry from the previous admixed generation, respectively (Supplementary Table 2). The Epochs established by Figure 3, Table 1, and Table 2 of Mooney *et al.* were used to guide the mixing proportions (Epoch 1: 1610–1808; Epoch 2: 1808–1865; Epoch 3: 1865–1965).^28^ Note, the mixing schemes proposed below roughly follow these epochs but are not one-to-one since Mooney *et al.* used different slightly different generation times.^28^ *G*_1_ mixing proportions were

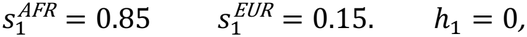

inspired from Table 2 of Mooney *et al*., for which a 15% European fraction was permissible in Epoch 1.^28^ *G*_2_ to *G*_7_ mixing proportions fixed *s*^EUR^_*g*_ to the median value of European ancestry in Epoch 1 in Table 2 of Mooney *et al.*,^28^ such that for *g* ∈ {2, …,7},

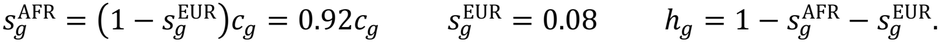

Here, *c*_g_, from Table 1 of Mooney *et al.*, is the fraction of non-European parents who are African to an individual in generation *g*.^28^ *G*_8_ to *G*_10_ mixing proportions fixed *s*_g_^AFR^ and *s*_g_^EUR^ to their median values in Epoch 2 in Table 2 of Mooney *et al.*, such that for g ∈ {8, 9, 10},

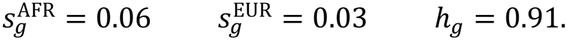

Finally, *G*_11_ to *G*_15_ the admixed population was self-reliant, and we used the mixing proportions

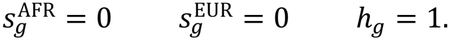

### Simulations

Simulations of the proposed model were run in *msprime 1.4.2* with the discrete-time Wright-Fisher model and accompanying contig information (i.e., chromosomes sizes) provided by the *stdpopsim 0.3.0* API.^5,6,50^ All 22 autosomes where independently simulated for 50 replicates with the HapMapII GRCh38 genetic map and mutation rate defined by the parameterization of Fu *et al.*^9,51^ We simulated 500 diploid samples from three populations each, where these populations represented a continental African population (AFR), a continental European population (EUR), and an African-European admixed population (ADX). The ‘add_census’ function was used on the *msprime 1.4.2* demography object to place a census immediately after the *G*_1_ admixture event in backward time.^50^ This implementation was used to recover true ancestry at the specified point in the tree sequence via *tspop 0.0.2*.^52^ We used the tree sequences and PLINK files for our analyses.

### Empirical Data

To provide an empirical analogue to the simulated models, whole genome sequencing data from the NYGC 1000 Genomes Project (1kG) was used.^14,17^ The data was subset to 74 individuals with African ancestry in the Southwest, U.S. (ASW), 178 Yoruba in Ibadan, Nigeria (YRI), and 179 Utah residents with Northern and Western European ancestry (CEU) individuals. Importantly, ASW, YRI, and CEU should be viewed as an empirical comparison cohort, not as a direct representation of the model. The genotype data was restricted to autosomal, biallelic sites that passed the 1kG Strict Mask^14,17^ and ENCODE Exclusion List Regions for GRCh38^53^—we refer to these retained regions as the “callable span” (Supplementary Table 11). We next removed samples with previously noted high autozygosity.^54^ Finally, unrelated individuals from each cohort were retained using *PLINK 2.00a4.3* with the KING kinship coefficient filter flag ‘--king-cutoff 0.0442’ (118 from YRI, 119 from CEU, and 50 from ASW retained).^55,56^

### Simulations with down sampling to empirical SNP density

To test sensitivity of our simulations to empirical data SNP densities, we down sampled the simulated biallelic-SNP VCF to the SNP density of our empirical analogue (Supplementary Table 11), since the New York Genome Center phased VCFs excluded project-wide singleton variants before phasing.^14^ The simulated VCF was restricted to the callable-span of the empirical analogue—comprising of the 1kG Strict Mask and ENCODE Exclusion List Regions.^14,17,53^ We calculated the SNP densities in non-overlapping 10 kilobase (kb) windows across all autosomes for the simulations and the empirical data using the *VCFtools 0.1.16* flag ‘--SNPdensity 10000’.^57^ We independently and randomly selected the SNP positions per window to retain in the simulated VCF using custom *python* scripts and *BCFtools 1.19*.^58^ In very rare cases that a simulated window had less SNPs than its empirical counterpart, we retained all simulated SNPs in that window.

### Kinship

For the base simulations, we estimated within-population pairwise kinship coefficients for AFR, EUR, and ADX using *PLINK 2.00a4.3* with the flag ‘--king-cutoff 0.0442’ to ascertain unrelated individuals.^55,56^ Then, KING coefficients were recalculated with only unrelated samples for chromosome-level analysis and saved with ‘--make-king-table’.

For the empirical data, we estimated within-population pairwise kinship coefficients for YRI, CEU, and ASW using *PLINK 2.00a4.3* on unrelated individuals and saved with ‘--make-king-table’(see *Empirical Data*).^55,56^ We obtained genome-wide empirical kinship estimates as well. In this case, we merged the chromosome level PLINK files using the *PLINK 2.00a4.3* flag ‘--pmerge-list’, then KING was recalculated per population with only unrelated individuals in the merged genome-wide data. For SNP-density-matched simulations, we applied the same process as in the base simulated data.

### Global ancestry

For the base simulations, we obtained true local ancestry from the tree sequence at a census immediately ancestral to the first admixed generation using *tspop 0.0.2* and summarized these intervals as per-individual global African and European ancestry proportions.^52^ We also estimated ancestry from genotype data after selecting KING-unrelated samples (see *Kinship*) and LD pruning with the *PLINK 2.00a4.3* flag ‘--indep-pairwise 50 10 0.1’, using supervised *ADMIXTURE 1.4.0* with simulated AFR and EUR reference samples, unsupervised *ADMIXTURE 1.4.0* at (*K* = 2), and *fastStructure 1.0-4-ge47212f* at (*K* = 2).^55,59,60^

For the empirical data, we estimated ancestry in the unrelated YRI, CEU, and ASW samples from genotype data that was LD pruned in the same manner as the simulated data. We ran supervised *ADMIXTURE 1.4.0* at (*K* = 2) with YRI and CEU as references, unsupervised *ADMIXTURE 1.4.0* and *fastStructure 1.0-4-ge47212f* at (*K* = 2, 3, 4, 5), and generated a *fastStructure 1.0-4-ge47212f* report on the optimal *K* using their provided ‘chooseK’ script.^59,60^ The same inference workflow was repeated on chromosome-merged data for genome-wide estimates. Note, we selected *K* = 2 for primary interpretation based on the ‘chooseK’ maximum-likelihood result and visual inspection, which indicated that higher *K*-partitions did not add additional interpretable ancestry structure.

For SNP-density-matched simulations, we estimated ancestry from KING-unrelated (see *Kinship*), LD-pruned genotype data derived from the down sampled VCFs in the same manner as the base simulated data. We applied supervised *ADMIXTURE 1.4.0* with simulated AFR and EUR references, unsupervised *ADMIXTURE 1.4.0* at (K=2), and *fastStructure 1.0-4-ge47212f* at (K=2);^59,60^ unlike the base simulations, this analysis did not use tree-sequence-derived ancestry.

### Diversity

For the base simulations, we calculated nucleotide diversity, *π*, directly from each tree sequence using the *tskit 1.0.3* function ‘diversity’ with ‘mode=“site”’ and ‘span_normalise=True’ across all haplotypes within each population.^61,62^ We calculated Watterson’s *θ* (*θ*_W_) using the *tskit 1.0.3* function ‘segregating_sites’ with ‘mode=“site”’ and ‘span_normalise=True’ to first get the number of segregating sites per base.^61,62^ This number was then divided by the *n* − 1-th harmonic number (*a_n_*), where *n* is the number of haplotypes sampled.

For the empirical data, we calculated *π* from the genotypes of unrelated individuals over the callable spans of the whole genome and intergenic regions. To identify the known canonical genic regions of the callable span—the complement of such being the intergenic regions—we used the Table Browser feature of the UCSC Genome Brower with inputs ‘Group: Genes and Gene Predictions’, ‘Track: GENCODE V49’, and ‘Table: knownGeneV39.knownCanonical’.^63,64^ We used the unbiased estimator from Mooney 2018 to calculate *π*.^29^ *θ*_W_ was calculated with both the whole genome and intergenic regions, segregating-site count, and *a_n_*. Genome-wide estimates pooled per-chromosome numerators and callable spans rather than averaging chromosome-level estimates.

For the SNP-density-matched simulations, we applied the same genotype-based estimators used for the empirical data to the density-matched VCFs, rather than calculating diversity from tree sequences. We calculated *π* and *θ*_W_ from all simulated individuals within each population over the empirical full-callable and intergenic spans. This placed the down sampled simulations on the same variant- and genotype-based estimation scale as the empirical data.

### Linkage Disequilibrium Decay

For the base simulations, we calculated LD decay from all simulated individuals within each population. We retained sites with a minor-allele frequency of at least 0.10 when calculated across the pooled simulated samples, then calculated within-population Rogers-Huff *r*^2^ from diploid genotypes by squaring the result of the *scikit-allel 1.3.13* function ‘rogers_huff_r’ function.^65,66^ We evaluated SNP pairs within non-overlapping 2 Megabase (Mb) physical windows and summarized finite pairwise *r*^2^ values in 5kb distance bins from 5kb to 2Mb.

For the empirical data, we used the same Rogers-Huff *r*^2^ calculation on the shared, filtered VCF, restricting each population to its retained unrelated individuals. The 0.10 minor allele frequency (MAF) threshold was applied across the pooled YRI, ASW, and CEU samples, then calculated within-population *r*^2^ was calculated in the same manner as the simulations for chromosome-level analysis. For genome-wide LD curves, we examined the ratio of the summed *r*^2^ and summed contributing pair counts across chromosomes within each distance bin, yielding a pair-weighted mean per bin rather than chromosome-weighted mean.

For the SNP-density-down sampled simulations, we applied the empirical VCF-based LD procedure to the density-matched simulated variants while retaining all simulated individuals in each population. Sites were filtered at pooled 0.10 MAF, Rogers-Huff *r*^2^ was calculated within populations, and pairwise values were summarized within 2Mb windows in 5kb distance bins.

Thus, the down sampled analyses matched the empirical genotype- and variant-density-based LD estimator while preserving the simulated population sample set.

### Site Frequency Spectrum

For the base simulations, we calculated a population-specific, unfolded site-frequency spectrum (SFS) directly from each tree sequence using the *tskit 1.0.3* function ‘allele_frequency_spectrum’ with `polarised=True`, `span_normalise=False`, and ‘mode=“site”’.^61,62^ Each spectrum was projected by hypergeometric sampling to 100 haplotypes (50 diploid individuals) for comparability across populations, then binned on MAF for plotting.^4,67^

For the empirical data, we derived a population-specific SFS from allele counts among unrelated individuals using custom *python* scripts that excluded non-biallelic or sites with missing data. The ancestral allelic states were not used. Thus, spectra are in minor-allele-count bins. Each population’s SFS was projected by hypergeometric sampling to 100 haplotypes, since there are only 50 unrelated diploid ASW individuals.^4,67^ Genome-wide spectra were generated by summing the projected, folded chromosome-level counts by population and minor-allele-count bin.

For the SNP-density-down sampled simulations, we derived a population-specific SFS from the density-matched genotype VCFs using all simulated individuals with custom *python* scripts that excluded non-biallelic or incompletely called sites. As for the empirical data, ancestral allelic states were not used, so each SFS underwent hypergeometric projection to 100 haplotypes for comparability across populations.^4,67^

### Bootstrap summaries

For the simulation summaries, we treated each of the 50 replicates as an independent estimate. For each statistic, source, population, chromosome, and, where appropriate, allele-count, LD-distance, or kinship bin, we calculated the mean across replicates and used the 2.5th and 97.5th percentiles of the replicate-level values as a 95% CI. To maintain comparable sample sizes, simulated ancestry and kinship summaries used a fixed-seed selection of individuals before calculating replicate-level statistics.

For empirical global ancestry, we resampled individuals with replacement 1,000 times and recalculated the mean or standard deviation in each resample. For empirical kinship, we resampled the observed pairwise kinship coefficients with replacement 1,000 times, recalculated the proportion of pairs in each kinship bin, and calculated 95% CIs from the 2.5th and 97.5th percentiles of the resulting bin proportions. Empirical diversity, SFS, and LD estimates were not bootstrapped and are shown as observed values.

### Bootstrap comparisons

For within-model population-to-population comparisons, model-to-model ADX comparisons, simulation-versus-ASW ancestry comparisons, and within-1kG kinships comparisons, we bootstrapped statistics of interest to calculate a nominal percentile 95% CI over 100,000 replicate iterations. Note that 1kG diversity, 1kG SFS, and 1kG LD population differences were calculated directly from the observed estimates and are reported without bootstrap CIs. Because the 95% CI was intended for hypothesis testing (*H*_0_: CI of the difference of interest contains 0) across multiple comparisons, we also calculated Bonferroni-style adjusted percentile CIs. The adjusted intervals used quantiles of α/2m and 1 – α/2m, where *α* = 0.05 and *m* was the number of comparisons in the corresponding analysis family. We interpreted a Bonferroni-adjusted CI that excluded zero as evidence against the null hypothesis of no difference. We used 100,000 bootstrap replicates to provide sufficient resolution in the extreme tails of the bootstrap distribution required for Bonferroni-adjusted 95% confidence intervals. All differences are reported as the left population or model minus the right population or model.

For ancestry, we compared ADX across between simulated models. In T.C.–T.C.D. and L.G.–L.G.D. comparisons, the same replicate identifiers were drawn within each iteration for each model being compared. For T.C.–L.G. comparisons, we independently resampled replicates from each source. We additionally compared ADX from each simulated model to empirical ASW by independently resampling simulation replicate estimates and ASW individuals. For chromosome-level comparison, the comparison family had *m* = 154 comparisons (22 chromosomes × 7 comparisons for each ancestry summary statistic). For the chromosome-specific simulation estimates compared to the genome-wide ASW estimate, *m* = 88 comparisons (22 chromosomes × 4 model-vs-ASW comparisons for each ancestry summary statistics).

For diversity, we compared *π* and *θ*_W_ between simulated populations within T.C. and T.C.D., including AFR–ADX, AFR–EUR, and ADX–EUR comparisons. We resampled matched replicates for T.C.–T.C.D. and L.G.–L.G.D. comparisons and independently resampled T.C. and L.G. replicates for T.C.–L.G. comparisons. We also compared ADX between simulated models. The diversity comparison family had *m* = 66 comparisons (22 chromosomes × 3 comparisons for each diversity statistic and comparison scope).

For SFS comparisons, we compared the number and proportion of minor alleles between simulated populations within T.C. and T.C.D. for each allele-count bin. We resampled matched replicates for T.C.–T.C.D. and L.G.–L.G.D. comparisons and independently resampled T.C. and L.G. replicates for T.C.–L.G. comparisons. We also compared ADX between simulated models. The SFS comparison family had *m* = 45 comparisons (15 minor-allele-count bins × 3 comparisons for each measure and comparison scope).

For LD comparisons, we compared mean linkage disequilibrium between simulated populations within T.C. and T.C.D. for each physical-distance bin. We resampled matched replicates for T.C.–T.C.D. and L.G.–L.G.D. comparisons and independently resampled T.C. and L.G. replicates for T.C.–L.G. comparisons. We also compared ADX across simulated models. The LD comparison family had *m* = 120 comparisons (40 distance bins × 3 comparisons for each comparison scope). Distance binds spanned 5kb to 200kb in 5-kb increments.

For kinship comparisons, we compared the proportion of simulated pairwise kinship estimates between populations within T.C. and T.C.D. in discrete kinship bin. We resampled matched simulation replicate identifiers and calculated the bin-wise population difference within each draw. We also compared ADX between simulated models. For empirical kinship comparisons, we independently resampled pairwise kinship coefficients within each 1kG population, recalculated the proportion of estimates in each bin, and then calculated the difference between populations. The kinship comparison family had *m* = 75 comparisons (25 kinship bins × 3 comparisons for each comparison scope). Kinship bins grouped KING coefficients into 0.01-sized bins from −0.2 to 0.05. Note that since only unrelated individuals were represented in these distributions, the max coefficient was 0.0442.

### Additional simulations to evaluate variant counts and sample size

To justify SNP-density downsampling as a means for simulated data to match 1kG data, we simulated 3 additional demographic models available in the stdpopsim catalogue^6,68^ using the stdpopsim CLI: “Two population out-of-Africa” (OutOfAfrica_2T12)^69,70^ “Three population out-of-Africa” (OutOfAfrica_3G09)^4^ and “American admixture” (AmericanAdmixture_4B18).^71,72^ OutOfAfrica_2T12 is the model proposed by Tennessen *et al.* and Fu *et al.* for which we used in building our model; OutOfAfrica_3G09 provides another demographic model with 3 modern populations; AmericanAdmixture_4B18 provides an example of a demographic model with a modern admixed population. All population were simulated independently for one replicate across all chromosomes with 500 individuals sampled per population (OutOfAfrica_2T12: AFR, EUR; OutOfAfrica_3G09: YRI, CEU, CHB; AmericanAdmixture_4B18: AFR, EUR, ASIA, ADMIX) and the number of segregating sites was noted (Supplementary Table 11).

We additionally simulated the T.C. and L.G. versions of our proposed model directly with sample sizes corresponding to the retained unrelated 1kG cohorts. Each simulation sampled 118 diploid AFR individuals, 119 diploid EUR individuals, and 50 diploid ADX individuals, matching the retained YRI, CEU, and ASW sample sizes, respectively. These counts specify sampled individuals rather than demographic effective population sizes. We generated one replicate of each autosome under each growth trajectory, for 44 chromosome-by-model simulations, using the same generation-resolved demographic histories and mixing proportions as the main simulations, and the number of segregating sites was noted (Supplementary Table 11).

## Code Availability

Code for the simulations and analysis can be found at https://github.com/eyedn/OOA_NAAdmixture.

## Acknowledgements

The authors would like to thank members of the Mooney and Edge Labs for helpful conversations during this work. Research reported in this publication was supported by the National Institute of General Medical Sciences of the National Institutes of Health under Award Number R35GM159982 (awarded to JAM and supporting ALK). The content is solely the responsibility of the authors and does not necessarily represent the official views of the National Institutes of Health. The authors acknowledge the Center for Advanced Research Computing (CARC) at the University of Southern California for providing computing resources that have contributed to the research results reported within this publication. URL: https://carc.usc.edu.

## Supplementary Figures

**Supplementary Figure 1:**
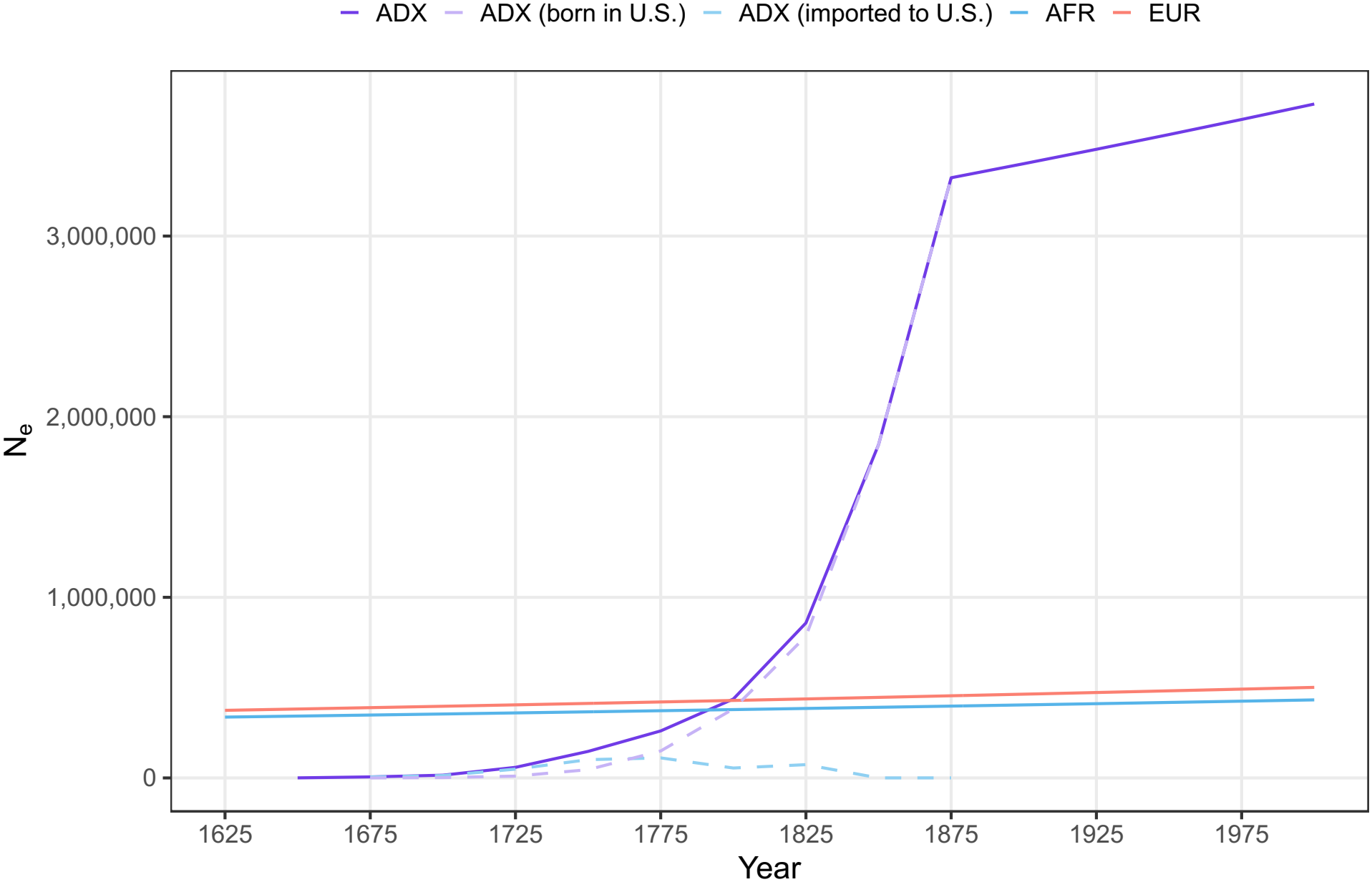
Effective population size trajectories under the large-growth model. Effective population size (Nₑ) trajectories for African (AFR), European (EUR), and admixed (ADX) populations under the large-growth model (L.G.). The ADX trajectory incorporates the full historical growth record before transitioning to modern exponential growth. Dashed curves distinguish historical effective-size contributions from individuals born in the United States and individuals forcibly imported to the United States. L.G. shares the early history and generation-specific mixing proportions of the Tennessen-consistent model but reaches a larger contemporary ADX effective size.

**Supplementary Figure 2:**
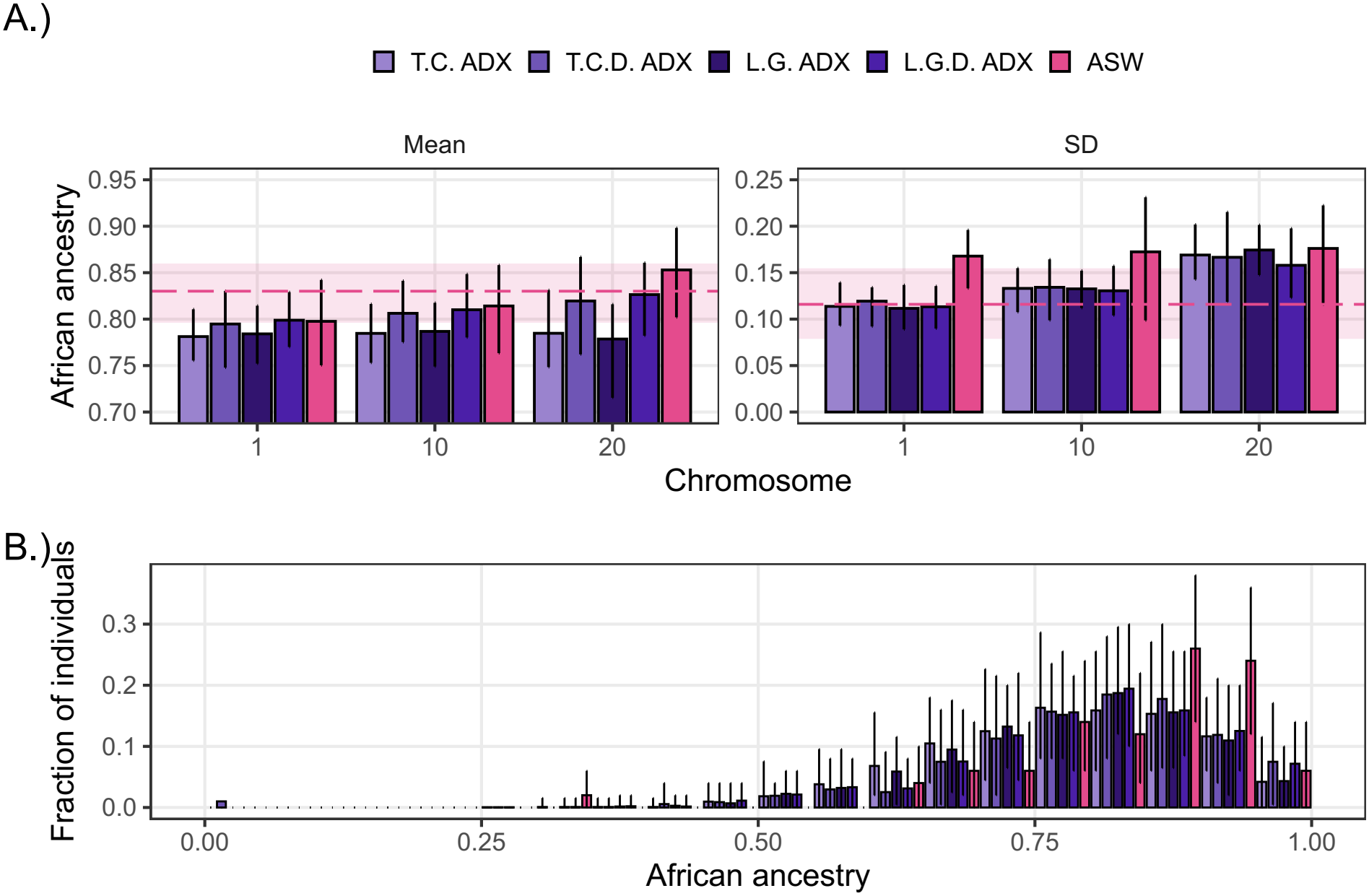
African ancestry summaries across both growth models and their density-matched counterparts. A.) Mean and standard deviation of individual African ancestry proportions on chromosomes 1, 10, and 20 in T.C., T.C.D., L.G., L.G.D., and empirical ASW. Dashed lines and shaded bands show genome-wide ASW estimates and bootstrap 95% confidence intervals. B.) Ancestry distributions for simulated chromosome 1 and genome-wide ASW, using bins of width 0.05. T.C. and L.G. use tree-sequence-derived ancestry; T.C.D., L.G.D., and ASW use genotype-based ADMIXTURE estimates at K = 2. Simulated bars summarize 50 replicates, with 2.5th– 97.5th percentile intervals; empirical error bars show bootstrap 95% confidence intervals. T.C. and L.G. denote the Tennessen-consistent and large-growth models, respectively, and D denotes SNP-density matching.

**Supplementary Figure 3:**
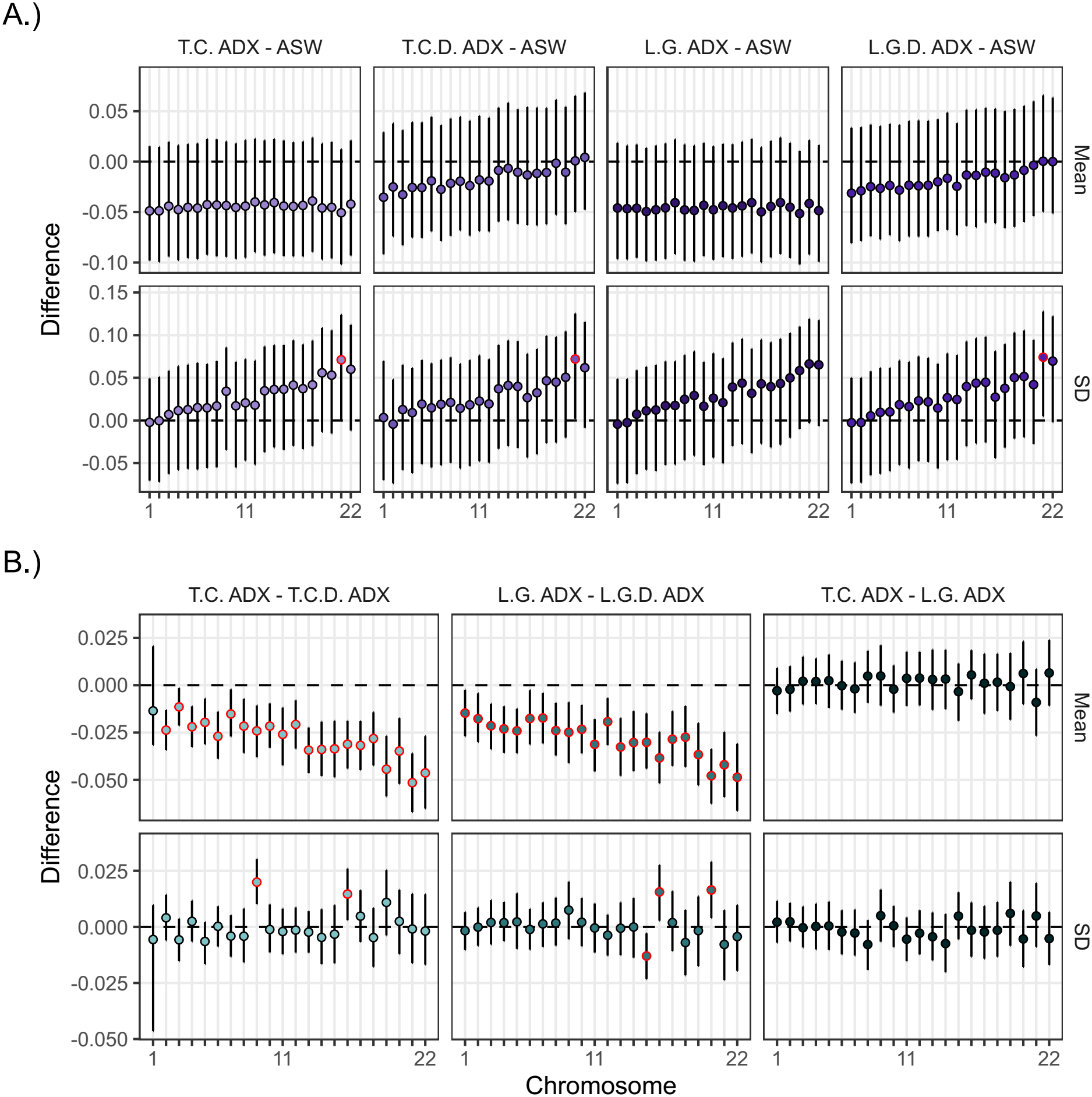
Differences in mean African ancestry and ancestry standard deviation. A.) Chromosome-specific simulated ADX summaries minus the corresponding genome-wide ASW summary for each model. B.) Chromosome-specific differences between base and density-matched simulations and between the two growth models: T.C. − T.C.D., L.G. − L.G.D., and T.C. − L.G. Rows distinguish mean ancestry and ancestry standard deviation. Points show estimated differences, and vertical lines show Bonferroni-adjusted bootstrap confidence intervals controlling the comparison-family error rate at 0.05. Red outlines identify intervals that exclude zero; dashed horizontal lines mark no difference. All differences are calculated as the first named model or population minus the second.

**Supplementary Figure 4:**
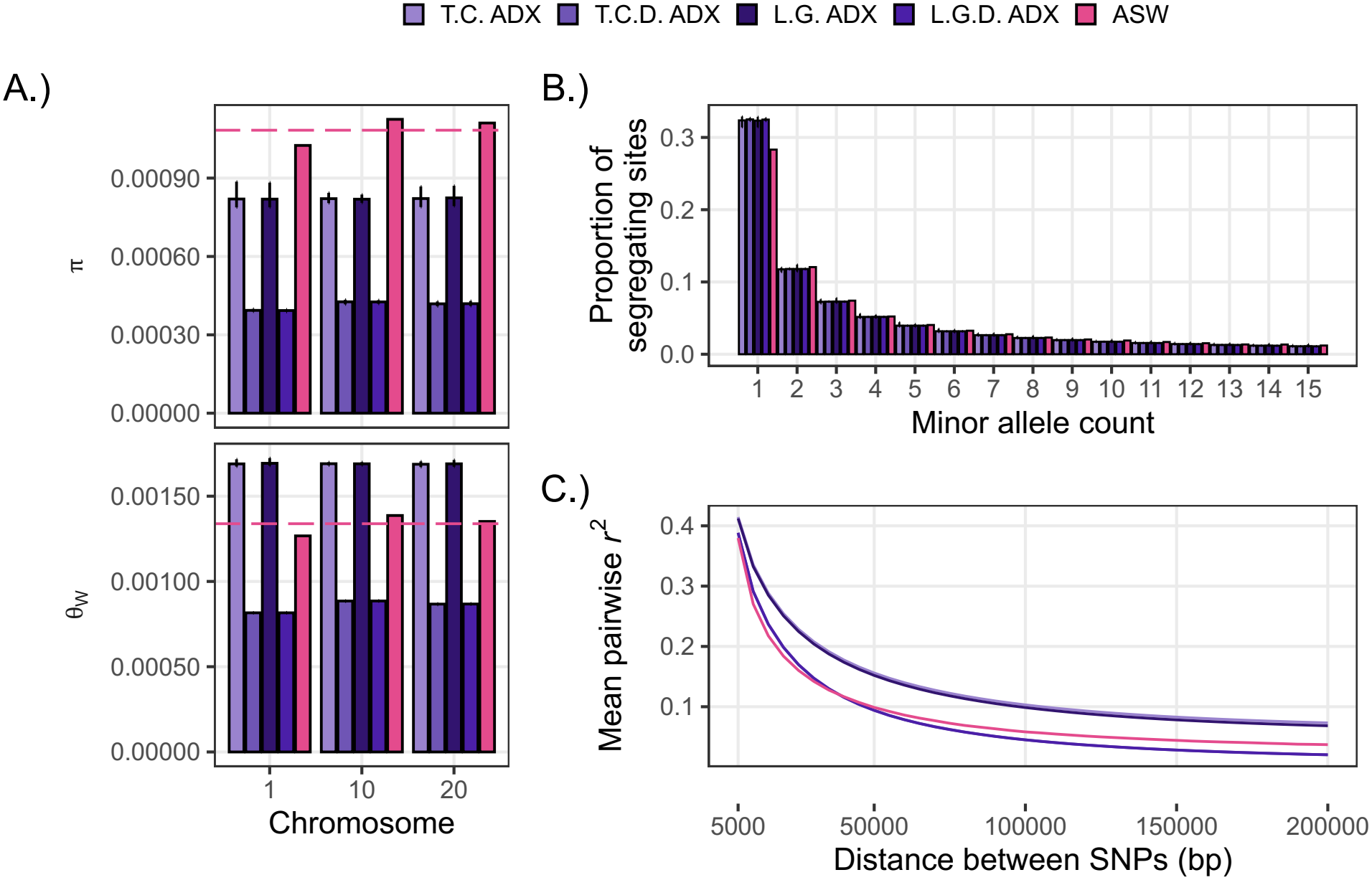
Genetic diversity, allele-frequency spectra, and linkage disequilibrium across simulated admixed populations and ASW. Comparisons include ADX from both growth models and their SNP-density-matched counterparts, alongside empirical ASW. A.) Nucleotide diversity (π; upper panel) and Watterson’s θ (θ_W_; lower panel) on chromosomes 1, 10, and 20. Dashed lines show genome-wide ASW estimates. B.) Chromosome 1 site-frequency spectra projected to 100 haplotypes, showing the proportions of segregating sites in minor-allele-count bins 1–15. C.) Chromosome 1 mean r² in 5-kb distance bins from 5 to 200 kb. Simulated bars and curves summarize 50 replicates; error bars and ribbons span the 2.5th–97.5th percentiles. Empirical values are observed estimates without bootstrap intervals.

**Supplementary Figure 5:**
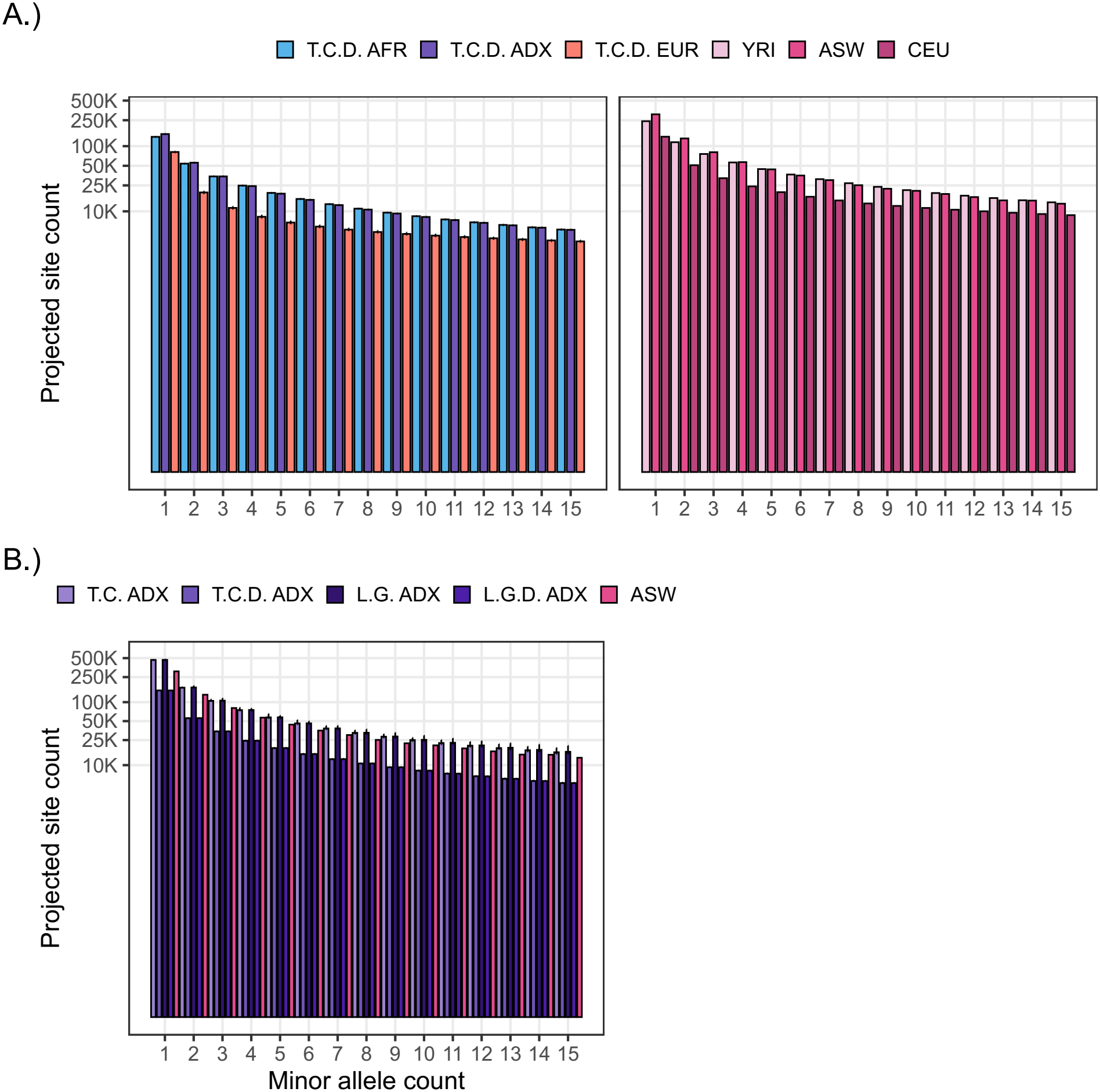
Projected numbers of segregating sites across minor-allele-count bins. Chromosome 1 site-frequency spectra projected to 100 haplotypes, displayed as site counts rather than proportions. A.) SNP-density-matched Tennessen-consistent populations (T.C.D. AFR, ADX, and EUR; left) and empirical YRI, ASW, and CEU populations (right). B.) ADX from T.C., T.C.D., L.G., and L.G.D., compared with ASW. Minor-allele-count bins 1–15 are shown, with bin 1 representing singletons. The vertical axis uses a logarithmic scale. Simulated bars show mean projected counts across 50 replicates, with error bars spanning the 2.5th–97.5th percentiles. Empirical counts are observed projected estimates without bootstrap intervals.

**Supplementary Figure 6:**
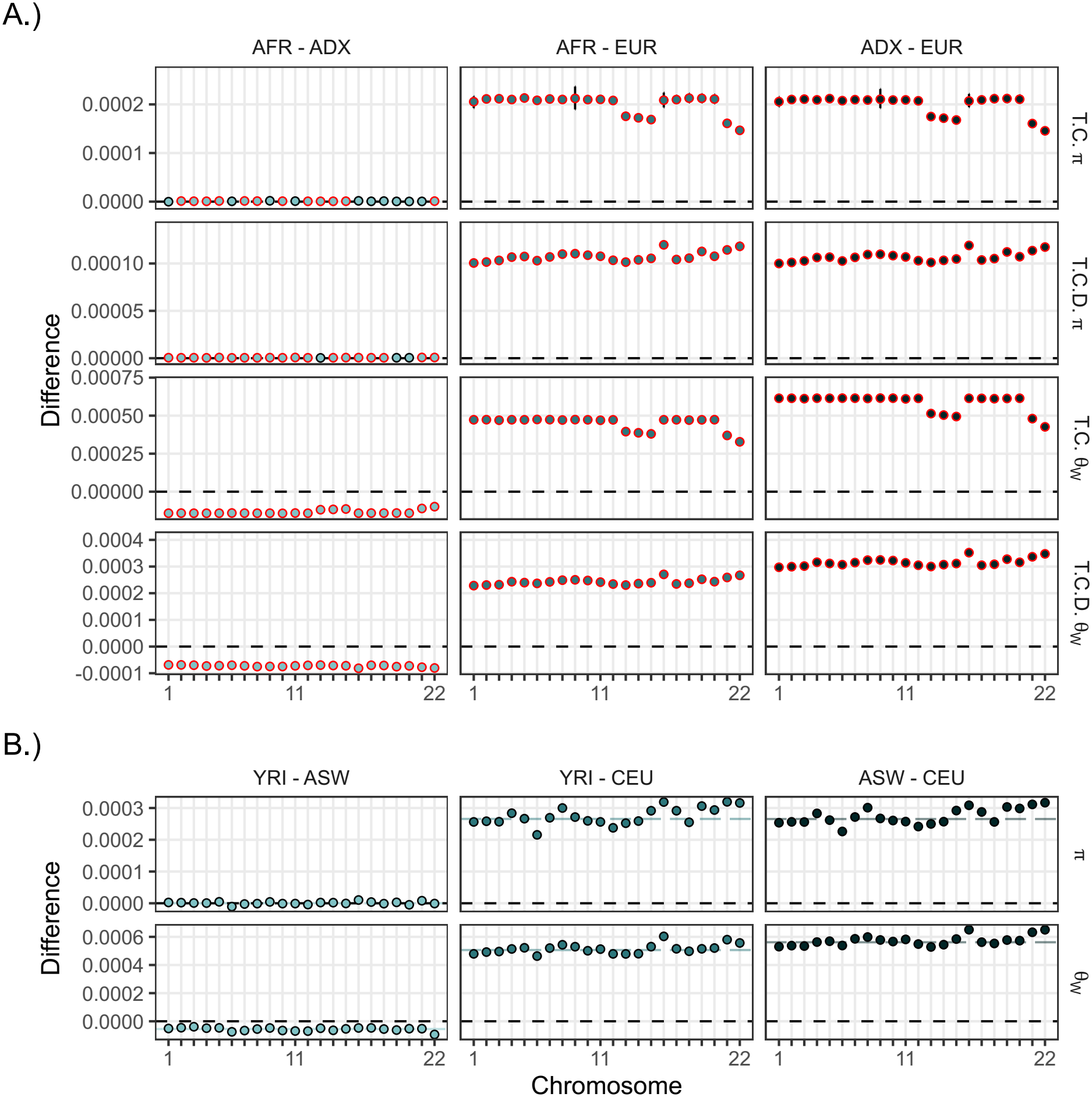
Within-source population differences in genetic diversity. Chromosome-level differences in nucleotide diversity (π) and Watterson’s θ (θ_W_) across the 22 autosomes. A.) AFR − ADX, AFR − EUR, and ADX − EUR differences within base Tennessen-consistent simulations (T.C.) and their SNP-density-matched counterparts (T.C.D.). B.) Corresponding empirical differences: YRI − ASW, YRI − CEU, and ASW − CEU. Simulated points show estimated differences with Bonferroni-adjusted bootstrap confidence intervals; red outlines identify intervals excluding zero. Empirical points show observed differences without bootstrap intervals, and colored horizontal lines indicate genome-wide empirical differences. Black dashed lines mark zero. Each difference is calculated as the first named population minus the second.

**Supplementary Figure 7:**
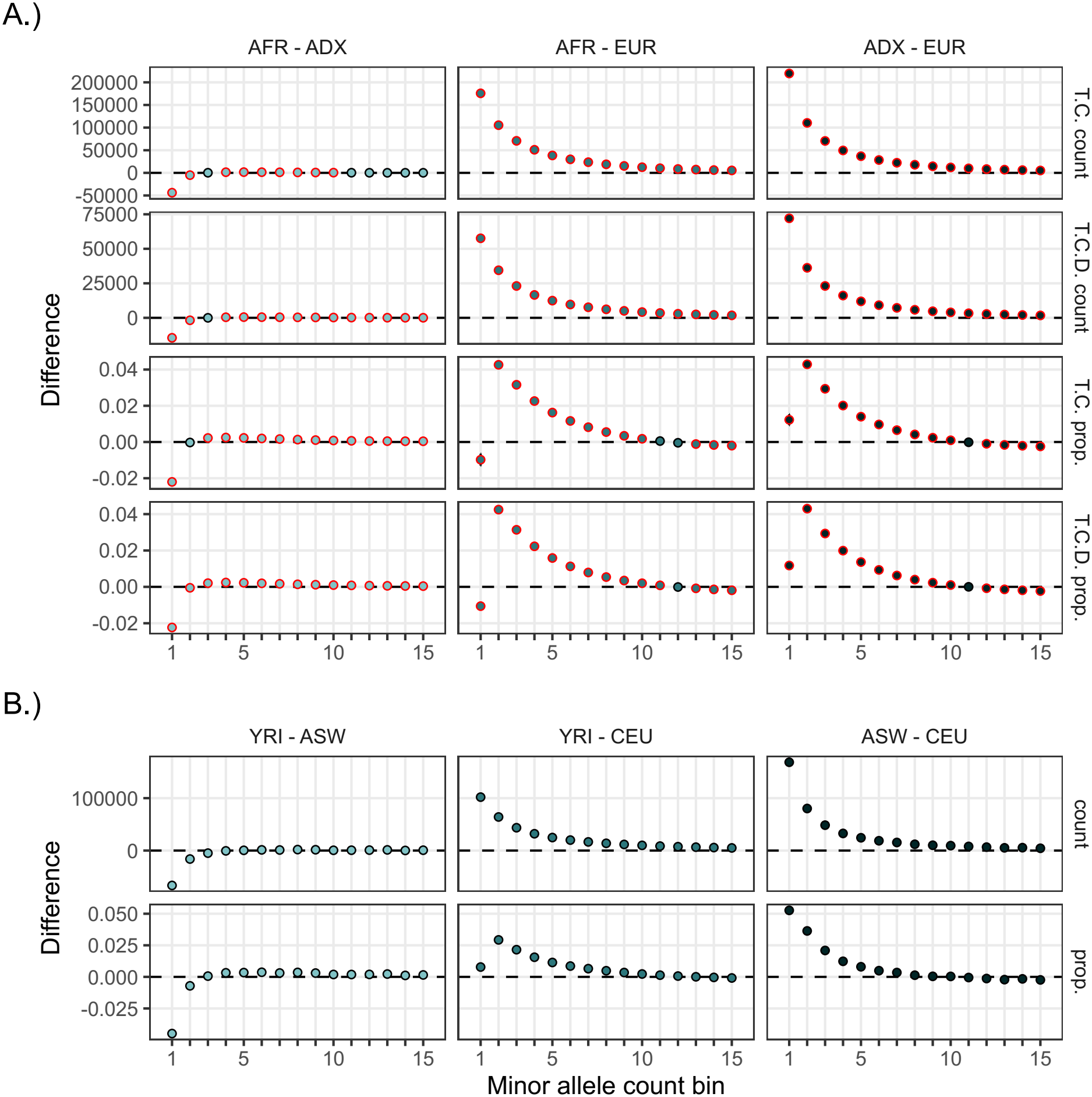
Within-source population differences in site-frequency spectra. Chromosome 1 differences in projected site counts and proportions for minor-allele-count bins 1–15 after projection to 100 haplotypes. A.) AFR − ADX, AFR − EUR, and ADX − EUR differences within T.C. and T.C.D. B.) Corresponding empirical YRI − ASW, YRI − CEU, and ASW − CEU differences. Rows distinguish site counts from proportions. Simulated points show estimated differences with Bonferroni-adjusted bootstrap confidence intervals; red outlines identify intervals excluding zero. Empirical differences are observed estimates without bootstrap intervals. Dashed horizontal lines mark zero, and positive values indicate a larger count or proportion in the first named population.

**Supplementary Figure 8:**
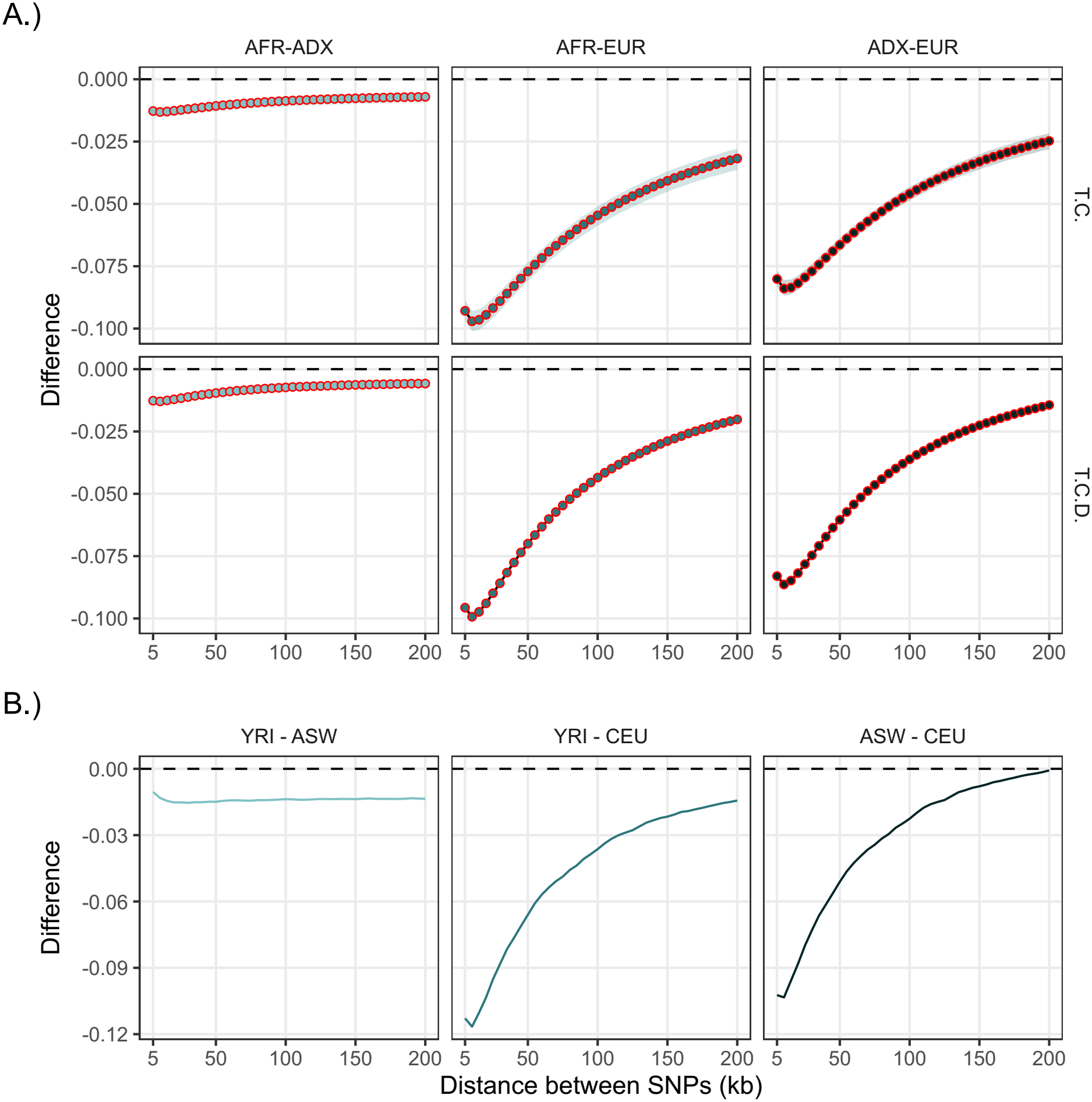
Within-source population differences in linkage disequilibrium decay. Chromosome 1 differences in mean within-population r², evaluated in 5-kb distance bins from 5 to 200 kb. A.) AFR − ADX, AFR − EUR, and ADX − EUR differences within T.C. and T.C.D. B.) Corresponding empirical YRI − ASW, YRI − CEU, and ASW − CEU differences. Simulated points and curves show estimated differences, with shaded bands indicating Bonferroni-adjusted bootstrap confidence intervals. Red point outlines identify distance bins whose intervals exclude zero. Empirical curves show observed differences without bootstrap intervals. Dashed horizontal lines mark zero; negative values indicate lower LD in the first named population.

**Supplementary Figure 9:**
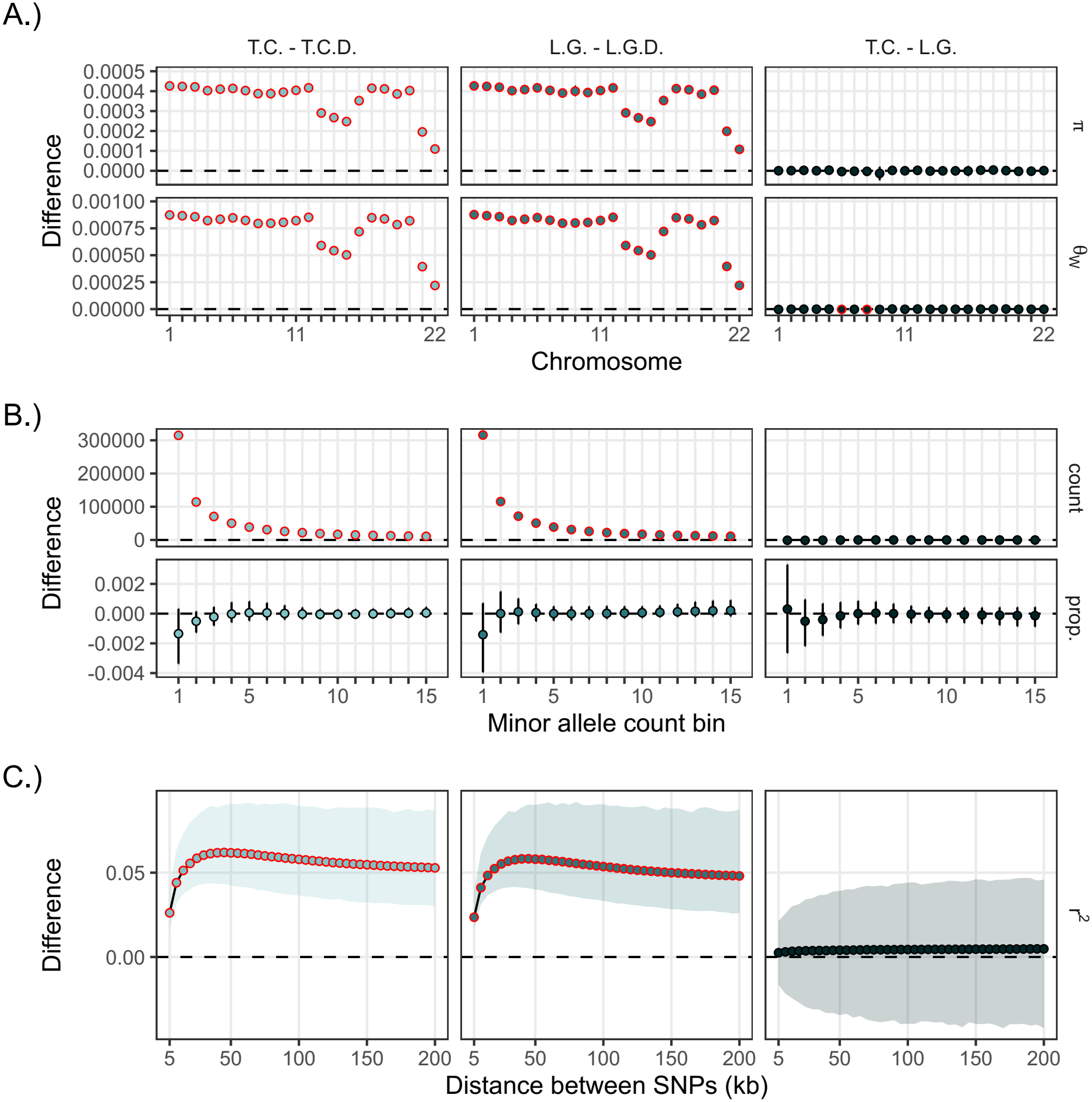
Effects of growth trajectory and SNP-density matching on admixed-population summaries. ADX differences between T.C. − T.C.D., L.G. − L.G.D., and T.C. − L.G. A.) Differences in nucleotide diversity (π) and Watterson’s θ (θ_W_) across all 22 autosomes. B.) Chromosome 1 differences in projected site counts and proportions across minor-allele-count bins 1–15, following projection to 100 haplotypes. C.) Chromosome 1 differences in mean r² across 5-kb distance bins from 5 to 200 kb. Points show estimated differences; vertical intervals in A–B and shaded bands in C show Bonferroni-adjusted bootstrap confidence intervals. Red outlines identify intervals excluding zero, and dashed lines mark zero. Differences are calculated as the first named model minus the second.

**Supplementary Figure 10:**
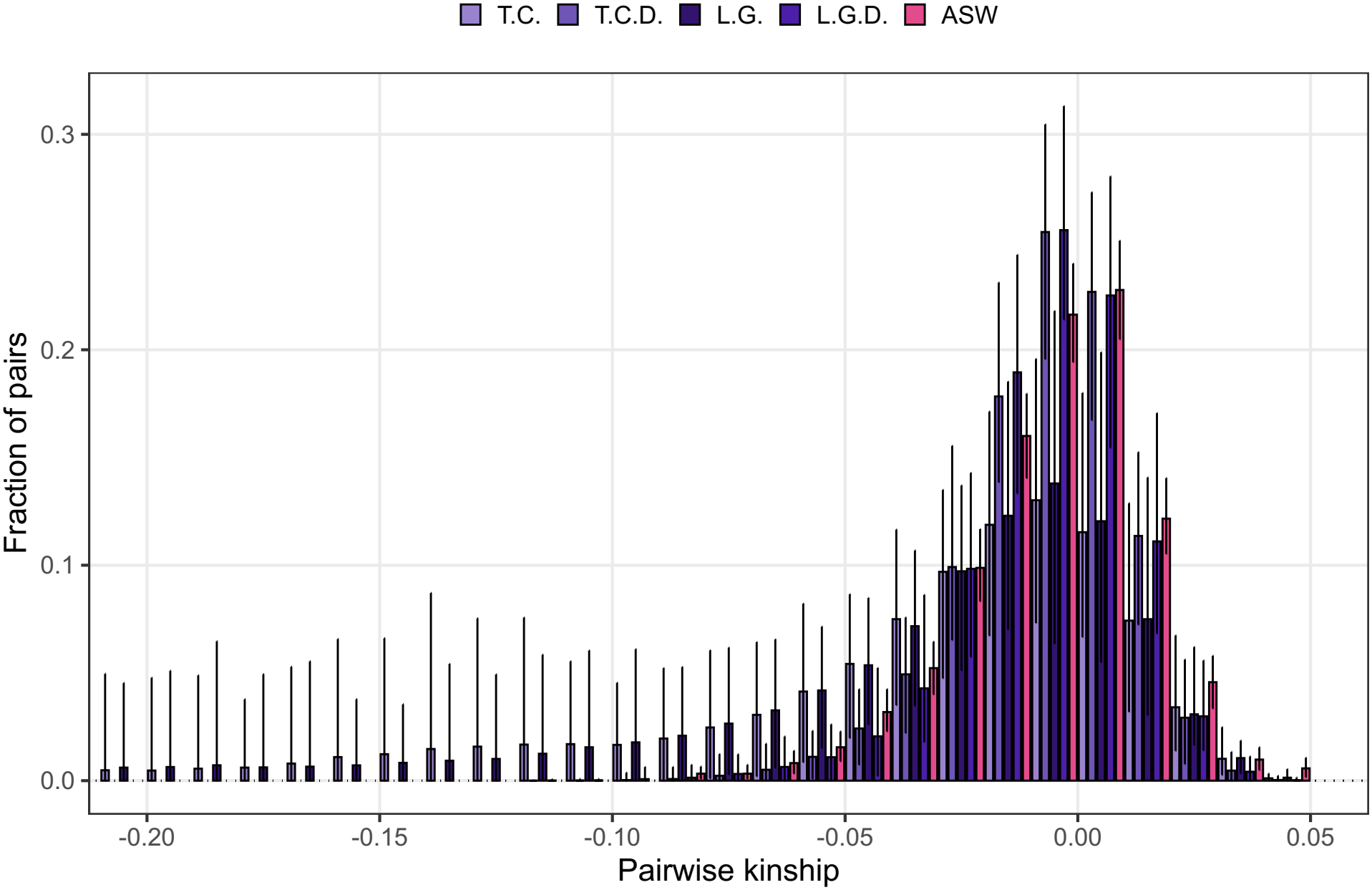
Within-population KING kinship distributions across simulated ADX models and ASW. Chromosome 1 distributions of pairwise KING coefficients in T.C., T.C.D., L.G., L.G.D., and empirical ASW. Bars show fractions of within-population pairs in coefficient bins of width 0.01, using individuals retained as unrelated with a KING cutoff of 0.0442. Simulated bars show mean bin proportions across 50 replicates, with error bars spanning the 2.5th–97.5th percentiles. Empirical error bars show bootstrap 95% confidence intervals from resampling pairwise coefficients.

**Supplementary Figure 11:**
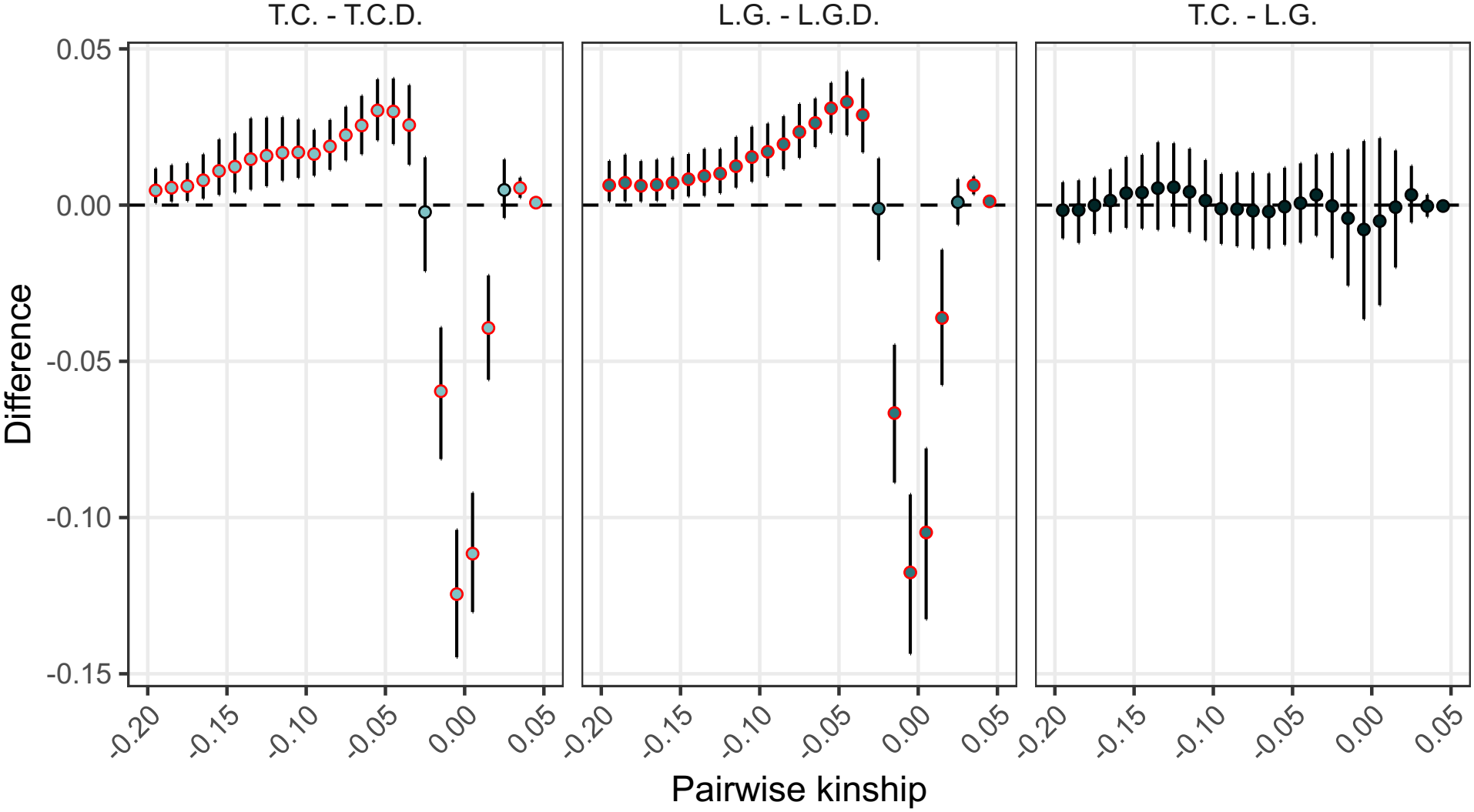
Population and model differences in KING kinship distributions. Chromosome 1 differences in the fractions of unrelated within-population pairs falling in KING coefficient bins of width 0.01. A) AFR − ADX, AFR − EUR, and ADX − EUR differences within T.C. and T.C.D. B) Empirical YRI − ASW, YRI − CEU, and ASW − CEU contrasts. C) ADX differences between T.C. − T.C.D., L.G. − L.G.D., and T.C. − L.G. Points show estimated differences with Bonferroni-adjusted bootstrap confidence intervals. Red outlines identify intervals excluding zero; dashed lines mark zero. Positive values indicate a larger fraction of pairs in the first named population or model within that coefficient bin.

## Supplementary Tables

**Supplementary Table 1: Historical demographic inputs and generation-specific effective population sizes.** Historical population estimates and derived effective population sizes (Nₑ) for fifteen 25-year generations spanning 1625–2000. Columns report generation boundaries, population size at the end of each generation, numbers of individuals forcibly imported to the United States, births, and annual birth rates per 1,000 individuals. Separate columns provide the effective-size contributions from U.S.-born and imported individuals and the resulting ADX Nₑ under T.C. and L.G. Component estimates are reported for generations in which the historical partition-based calculation applies.

**Supplementary Table 2: Generation-specific mixing proportions.** Proportions contributed by African source individuals (s.afr), European source individuals (s.eur), and individuals from the preceding admixed generation (h) to each of the fifteen modeled generations. Contributions sum to one within each generation and are shared by T.C. and L.G. These values specify the generation-level mixing schedule rather than the cumulative African and European ancestry proportions of contemporary individuals.

**Supplementary Table 3: Mean African ancestry proportions.** Mean individual African ancestry proportions across the 22 autosomes in simulated ADX under T.C., T.C.D., L.G., and L.G.D., alongside empirical ASW. Base simulations use tree-sequence-derived ancestry, whereas density-matched simulations and ASW use genotype-based ADMIXTURE estimates at K = 2. Values are expressed as proportions on a 0–1 scale. The genome-wide column reports the ASW estimate; simulated chromosome-level entries are means across replicates.

**Supplementary Table 4: Standard deviations of African ancestry proportions.** Standard deviations of individual African ancestry proportions across the 22 autosomes in simulated ADX and empirical ASW. Simulated entries report the mean of the within-replicate standard deviations, rather than variation among replicate means. Base simulations use tree-sequence-derived ancestry; density-matched simulations and ASW use genotype-based ADMIXTURE estimates at K = 2. Values are expressed on the ancestry-proportion scale, and the genome-wide column reports the ASW estimate.

**Supplementary Table 5: Nucleotide diversity by population and chromosome.** Nucleotide diversity (π), expressed as the average number of nucleotide differences per site between two sampled haplotypes. Columns report estimates for each autosome and, where available, the genome-wide empirical estimate. Base simulation estimates are calculated from tree sequences over simulated chromosome spans; density-matched and empirical estimates use genotype data over callable intergenic regions. Rows distinguish the simulation model or empirical source and population. Genome-wide empirical estimates pool chromosome-level numerators and callable spans.

**Supplementary Table 6: Watterson’s** θ **by population and chromosome.** Watterson’s θ per site, calculated from the number of segregating sites and the sample-size-dependent harmonic sum. Columns report estimates for each autosome and, where available, the genome-wide empirical estimate. Base simulation estimates use tree sequences over simulated chromosome spans; density-matched and empirical estimates use callable intergenic regions. Rows distinguish data source and population. Genome-wide empirical estimates are calculated from pooled segregating-site counts and callable spans.

**Supplementary Table 7: Projected site-frequency-spectrum counts on chromosome 1.** Numbers of segregating sites in minor-allele-count bins 1–15 after hypergeometric projection of each population’s chromosome 1 spectrum to 100 haplotypes, equivalent to 50 diploid individuals. Bin 1 represents singletons. Rows distinguish simulation source and population or empirical cohort. Counts can be fractional because projection produces expected counts and simulated estimates are averaged across replicates.

**Supplementary Table 8: Projected site-frequency-spectrum proportions on chromosome 1.** Proportions of segregating sites in minor-allele-count bins 1–15 after projection to 100 haplotypes. Each bin count is normalized by the total count in the complete projected, folded spectrum, rather than only the displayed bins. Consequently, the reported proportions need not sum to one. Rows distinguish simulation source and population or empirical cohort; bin 1 gives the singleton proportion.

**Supplementary Table 9: Linkage disequilibrium decay on chromosome 1**. Mean within-population Rogers–Huff r² across SNP pairs grouped into 5-kb physical-distance bins from 5 to 200 kb. Column labels specify distance bins in base pairs. Analyses retain variants meeting the pooled minor-allele-frequency threshold of 0.10, then calculate LD separately within each population. Rows distinguish simulation source and population or empirical cohort. Simulated entries report mean bin estimates across replicates.

**Supplementary Table 10: Within-population KING kinship distributions on chromosome 1.** Fractions of within-population pairs falling in KING kinship-coefficient bins of width 0.01, spanning −0.20 to 0.05. Analyses use individuals retained as unrelated with a KING cutoff of 0.0442. Column labels denote intervals that include the lower boundary and exclude the upper boundary. Rows distinguish simulation source and population or empirical cohort. Simulated entries report mean bin proportions across replicates.

**Supplementary Table 11: Autosomal lengths, callable spans, and SNP counts across empirical and simulated datasets.** GRCh38 autosomal lengths and callable spans, in base pairs, alongside joint SNP-site counts across the populations represented in each dataset. Empirical columns distinguish all 1000 Genomes populations from the YRI–ASW–CEU subset and report counts before and after applying the 1kG Strict Mask and ENCODE exclusion regions. Simulation columns report counts from replicate 1 of T.C., T.C.D., L.G., and L.G.D., and from one replicate per chromosome of OutOfAfrica_2T12, OutOfAfrica_3G09, and AmericanAdmixture_4B18. Additional T.C. and L.G. columns report simulations generated directly with 118 AFR, 119 EUR, and 50 ADX diploid individuals, matching the retained empirical population sample sizes. These sample-size-matched simulations are distinct from SNP-density-matched T.C.D. and L.G.D.

